# Stability, biodistribution, pharmacokinetic and pharmacodynamic properties of pain-relieving peptide mambalgin-1 and a stabilized variant

**DOI:** 10.64898/2026.12.19.775418

**Authors:** Nicolo Tonali, Miguel Salinas, Mathilde Keck, Anne Baron, Gilles Mourier, Pascal Kessler, Sylvie Diochot, Abdelkrim Alloui, Peggy Barbe, Justyne Vetel, Rayen Karoui, Melissa de Souza, Pavel Shpak, Denis Servent, Eric Lingueglia

## Abstract

Mambalgins (Mamb) are snake three-finger toxins acting as pain-relieving peptides in rodents mostly through an opioid-independent pathway involving the specific inhibition of a set of Acid-Sensing Ion Channels (ASICs) widely expressed throughout the pain pathways (ASIC1a- and ASIC1b-containing channels). We investigate here the properties of the Mamb1 isoform and an analog. Mamb1 was quickly degraded in the serum (almost undetectable after 4h) under the combined effect of carboxypeptidases and trypsin-like activities. We produced a stabilized analog (Mamb1-Stab) incorporating two modifications, a C-terminal amidation and substitution of Asn29 with D-alanine, displaying no detectable degradation in human serum after up to 48h. Mamb1-Stab and Mamb1 inhibit ASICs with almost similar IC_50_ values. PK and biodistribution analysis of radiolabeled forms showed that Mamb1-Stab exhibited higher early circulating radioactivity than Mamb1 up to 10 min after i.v. administration, and that following exit from the blood compartment 20 min after injection, more radioactivity is found associated with various organs but none in brain and spinal cord. The Mamb1-Stab analog retains the analgesic potency of Mamb1 in two mouse pain models (inflammatory and neuropathic), with a longer lasting effect in the CCI model of neuropathic pain. In a non-GLP toxicity study in rats, Mamb1-Stab is well tolerated when administered i.v. daily for 7 consecutive days at approximately 50-fold the pharmacologically active dose. Together, the Mamb1-Stab serum stability, its early blood kinetics, its biodistribution, its GOF in a chronic pain model, and its lack of apparent toxicity make this peptide analog of Mamb1 of interest in pathophysiological situations involving ASICs.

**Highlights:**

- Mambalgin 1 (Mamb1) is quickly degraded in the serum (almost undetectable at 4h)
- Mamb1-Stab is a stabilized analog (two modifications) with similar IC_50_ on ASICs
- PK/biodistribution are compatible with higher early plasma exposure of Mamb1-Stab
- Mamb1-Stab has a longer lasting effect than Mamb1 in a model of neuropathic pain
- Mamb1-Stab has no toxicity when i.v. injected daily (7d) at 50X the analgesic dose

## 1. Introduction

Mambalgin (Mamb) is a three-finger peptide toxin of 57 amino acids existing as 3 isoforms (Mamb1, 2 & 3, which only differ by one amino acid) isolated from mamba snake venoms, [1, 2]. They are accessible to solid-phase chemical synthesis [3, 4]. Acting as pain-relieving peptides in rodents [2, 5, 6], they can be as potent as morphine with fewer unwanted side effects and mostly through an opioid-independent pathway involving the specific inhibition of ASIC1a- and ASIC1b-containing channels, a set of Acid-Sensing Ion Channels (ASICs) widely expressed throughout the pain pathways. ASICs [7] are amiloride-sensitive and voltage-independent cation channels that predominantly conduct Na^+^ ions and are activated by extracellular acidification (except ASIC4) and lipids (for ASIC3-containing channels) [8]. They are widely expressed in the peripheral and the central nervous systems, where they are involved in physiological and pathophysiological processes ranging from synaptic transmission and plasticity, neuronal injury to nociception and mechanoperception (for recent reviews, see [9–11]). In addition to their role in pain [2, 12], ASICs also emerge as interesting targets with potential clinical applications in mood disorders, fear and addiction [11, 13, 14], as well as in neuronal damages associated with stroke and neurodegenerative diseases [15, 16], and cancer [17, 18] illustrating the potential therapeutic value of specific inhibitors like Mamb [5, 6, 19, 20]. Therefore, the aim of this study was to evaluate the *in vitro* stability and *in vivo* bioavailability of Mamb1 as well as to conduct peptide engineering in order to enhance these properties and increase its anti-nociceptive activity without impacting its toxicity.

## 2. Materials and methods

### 2.1 Mamb1, Mamb1-N3, Mamb1-Stab and Mamb1-Stab-N3 synthesis, refolding and purification

All Mamb isoforms have the same pharmacological properties [21], and mambalgin-1 has been used for peptide optimization. The synthesis of mambalgin-1 (Mamb1) and its derivatives (Mamb1-N₃, Mamb1-Stab, and Mamb1-Stab-N₃) was performed on a Protein Technologies, Inc Prelude synthesizer at a 12.5 μmol scale according to the protocol previously described for Mamb1 by Mourier et al. (2016) [3], which incorporates pseudoproline residues at positions Thr11, Thr23, and Ser40 to minimize peptide chain aggregation during synthesis, and yield several milligrams of highly pure linear peptides after RP-HPLC purification, as illustrated for Mamb1-Stab (Fig. 2). Regeneration of the native serine and threonine residues from the corresponding oxazolidine pseudoproline moieties occurred during the standard TFA-mediated cleavage step. Peptides were synthesized by Fmoc solid-phase peptide synthesis using HCTU as the coupling reagent, with standard coupling times of 5 min. For the incorporation of pseudoproline residues, coupling times were extended to 10 min. In addition, double couplings were performed for residues within sequence segments 1–5 (LKCYQ) and 30–34 (LKLIL) to ensure complete incorporation.

For Mamb1-Stab and Mamb1-Stab-N₃, a Rink amide resin LL (100-200 mesh) was used to obtain the C-terminal carboxamide and generate C-terminally amidated peptides, and Asn29 was replaced by D-Ala to enhance peptide stability. For the azide-functionalized analogues (Mamb1-N₃ and Mamb1-Stab-N₃), the C-terminal lysine (position 57) was substituted with azido-lysine to introduce the azide moiety. Once the desired peptide chain has been assembled, the product was released from the resin using trifluoroacetic acid cocktail cleavage (TFA:H_2_O/Thioanisole:Anisole:TIPS, 82.5:5:5:5:2.5) and purified by semi preparative HPLC (C18 column), and the purified linear toxin was refolded under oxido-reductive (GSH:GSSG, 100:10) conditions, as previously described [3]. Oxidative folding of the peptides was achieved in 100 mM Tris buffer (pH 8.0) containing 500 mM guanidine hydrochloride and a redox system composed of reduced glutathione (GSH, 8 mM) and oxidized glutathione (GSSG, 1 mM), enabling the correct formation of the four disulfide bonds. The synthesized toxins were characterized by ESI-MS and analytical RP-HPLC, confirming the expected molecular mass and purity (Bruker, Germany). The Mamb1-Stab-N3 variant was functionally validated *in vitro* on recombinant rASIC1a channels with no significant difference between the IC₅₀ values of Mamb1 and Mamb1-Stab-N3 (Suppl. Fig. 6).

### 2.2 Mamb1 and Mamb1-Stab radiolabeling

Radiolabeling of Mamb1-N3 and Mamb1-Stab-N3 was performed using a click chemistry approach in order to couple the tritiated DBCO-propionate to the C-terminal residue of the toxins, according to the scheme reported on the Suppl. Fig. 1. Location of the DBCO-propionate addition onto the Mamb1 structure was based on the lack of interaction of this toxin’s part with ASIC highlighted on the Cryo-EM structures of this complex [22], which is fully consistent with the fact that the effect of Mamb1 on the Mamb1-K57A variant remains unchanged [3]. This approach was therefore expected to preserve the pharmacological properties of the toxin. The purity and molecular integrity of tritiated peptides were confirmed by RP-HPLC and ESI-MS.

Radiolabeling of DBCO-NH₂ with tritiated N-propionylsuccinimide (NPS) was performed as follows. Hot NPS (1.5 mCi) was evaporated from a 300 µL solution of ethyl acetate. The residue was diluted with 20 µL of dry DMF and mixed with solution of 50 µg of DBCO-NH₂ in the presence of 3 eq of DIPEA. The reaction was allowed to proceed at room temperature for 2 h and monitored by radio-HPLC (analytical conditions: solvent A, H₂O + 0.1% HCOOH; solvent B, ACN + 0.09% HCOOH; gradient 0–100% B in 10 min, flow 0.2 mL/min). After completion, the reaction mixture was diluted with 275 µL of A/B and purified by semi-preparative radio-HPLC (gradient 0–100% B in 10 min, flow 0.2 mL/min) in two equal portions. Fractions were collected, and the isolated product was evaporated in a SpeedVac at 41°C and used directly in subsequent peptide radiolabeling reactions.

Radiolabeling of Mamb1 and Mamb1-Stab was performed using the tritiated DBCO-propionate prepared above. Purified peptide (100 µg, 10 mg/mL in DMF) was reacted with radiolabeled DBCO-propionate (1000 µCi/mL) at room temperature (300 µCi). The reaction was allowed to proceed for 3 h for the radiolabeling step, followed by overnight incubation in the presence of cold DBCO-propionate (10 equivalents) to complete coupling.

Reaction progress was monitored by analytical radio-HPLC (solvent A, H₂O + 0.1% HCOOH; solvent B, ACN + 0.09% HCOOH; gradient 0–100% B in 10 min, flow 0.2 mL/min) and by MALDI-MS (TOF/TOF). Upon completion, the reaction mixture was purified by analytical radio-HPLC (gradient 0–100% B in 10 min, flow 0.2 mL/min) to isolate the radiolabeled peptide [³H]-Mamb1.

The purified radiolabeled peptides ([³H]-Mamb1 and [³H]-Mamb1-Stab) were collected and concentrated to dry and diluted in PBS 1X as necessary for subsequent biological experiments.

### 2.3 Stability of Mamb1 and Mamb1-Stab in serums

The stability of the toxins was evaluated in mouse and human serum from male AB plasma (Sigma-Aldrich, H4522). Briefly, 300 µL of serum was pre-incubated for 30 min at 37°C in 0.1 M phosphate buffer (pH 7.2), after which 50 µL of peptide solution (0.3 mM) was added. The mixture was vortexed and incubated at 37°C. Aliquots (30 µL) were collected at 1, 2, 4, 6, 8, 24, and 48h and immediately quenched with 70 µL of a solution containing 50% acetonitrile/H₂O, 0.1 M NaCl, and 1% TFA. Samples were then placed on ice for 5 min and centrifuged at 14,000 rpm for 10 min. Supernatants (2 × 20 µL) were analyzed by RP-HPLC using an XBridge BEH C18 column (300 Å, 5 µm; 250 × 10 mm; Waters, USA) at a flow rate of 1 mL/min, with solvent A (H₂O/0.1% TFA) and solvent B (acetonitrile/0.1% TFA), applying a linear gradient from 4% to 45% solvent B over 40 min. Peptide integrity was further assessed by Liquid Chromatography–Mass Spectrometry (LC-MS) using an ESI-MS system (Bruker, Germany). Each experiment was performed in duplicate.

### 2.4 Xenopus oocyte preparation, DNA injection and electrophysiology

Animal handling and experiments fully conformed to French and European legislations were approved by the local ethics committee and authorized by local governmental veterinary services (authorization number E06-152-5 delivered by the Ministry of Agriculture, Directorate of Veterinary Services), and by the French Ministry of National Education, Higher Education and Research (authorization number APAFIS#14012). Animals were anesthetized by exposure for 20 min to a 0.1% solution of 3-aminobenzoic acid ethyl ester (MS-222) (Sigma) buffered at pH 7.4. Oocytes were surgically removed and dissociated with collagenase type IA (Sigma) in the presence of trypsin inhibitor (Sigma), then injected into the nucleus in the animal hemisphere with 18-23 nL of pCI-rASIC1a (1-2 ng/µL), pCI-hASIC1a (1-2 ng/µL), pCI-rASIC1b (25 ng/µL), pCI-hASIC1b (25 ng/µL), pCI-rASIC1a:pCI-rASIC2a = 1:1 (1-5 ng/µL) or pCI-hASIC1a:pCI-hASIC2a = 1:1 (1-5 ng/µL) plasmids. Oocytes were kept at 19 °C in ND96 solution containing: 96 mM NaCl, 2 mM KCl, 1.8 mM CaCl_2_, 2 mM MgCl_2_, and 5 mM HEPES (pH 7.4 with NaOH) with penicillin (6 µg/ml) and streptomycin (5 µg/ml). ASIC currents generated by the heterologous expression of ASIC subunits were recorded 1–2 days after injection using the two-electrode voltage-clamp technique with two standard glass microelectrodes (0.5–2.5 mega-ohms) filled with 3 M KCl, and a manual setup (Dagan TEV 200 amplifier, Dagan Corp.). The electrodes were always implanted in the oocyte animal hemisphere, then oocytes were clamped at −50 mV, and ASIC currents were activated by rapid drop in extracellular pH induced by a microperfusion system. HEPES was replaced by MES (5 mM) in experiments performed using low pH (pH 6.5-4.0). Stimulation, data acquisition, and analysis for manual recordings were performed using pCLAMP 9.2 software (Axon Instruments). All experiments were performed at 19°C in ND96 solution supplemented with 0.05% fatty acid- and globulin-free-bovine serum albumin (Sigma) to prevent nonspecific adsorption of the peptides to tubing and containers. Synthetic Mamb1 and its variants were applied 30 s at pH 7.47 before and between the pH drop stimulations. The dose-response curves of the inhibitory effect of Mamb1 and its variants (current amplitude expressed in % of control amplitude) on the rat and human ASIC currents generated after the heterologous expression of homo- or hetero-trimeric channels were fitted by a sigmoidal curve, with its top value fixed to 100% (*I_max_*), using the Hill equation: *I*=*I_Bottom_* + (*I_max_*-*I_Bottom_*)/ [1 + (10^-pIC50^/10^-p[Toxin]^)*^n^*^H^] where *I*_max_ is the maximal current amplitude, *I_bottom_* the minimal current amplitude, IC_50_ is the half maximal inhibitory concentration of Mamb1 or its variants, pIC_50_ is -logIC_50_, [Toxin] is the variable concentration of toxin being tested and *n*_H_ is the Hill coefficient.

### 2.5 In vivo pharmacokinetic study

Procedures were validated in accordance with the French and European regulations for the care and protection of laboratory animals (Directive 2010/63/EU), and approved by the local animal ethics committee for animal experimentation (CEtEA, DSV Committee n°44). The study was authorized by the French Ministry of National Education, Higher Education and Research (agreement APAFIS#32015). The experiments were carried out using eight-week-old female inbred C57BL/6J mice (supplied by Janvier Labs, Le Genest-Saint-Isle, France) housed in groups of five to ten in polycarbonate cages under standard housing conditions, with food and water provided ad libitum. The mice were acclimatized for at least one week prior to the start of the study.

Whole-blood kinetic sampling involved four mice per compound (body weight: 18.13 −19.80 g). Tritiated wild-type mambalgin-1 (³H-Mamb1) and its stabilized counterpart (³H-Mamb1-Stab) had different initial molar radioactivities of 781.1 and 207.2 GBq/mmol, respectively. Each radiolabeled formulation was therefore supplemented with its own unlabeled peptide by isotopic dilution to administer the same total peptide dose of 0.35 nmol/mouse and the same quantity of radioactivity 74 kBq/mouse. Both formulations were injected intravenously in 100 µL of 5% DMSO-95 % NaCl 0.9%.

Serial blood samples (5 µL) were collected from the caudal vein at 3, 5, 10, 20, 30, 45, 60 and 90 min, and dropped directly into 5 mL of liquid scintillation cocktail (Ultima Gold™). β-radioactivity was measured in each sample for 1 min, with a single measurement per sample, using a Tri-Carb 4910TR liquid scintillation counter (PerkinElmer, Villebon-sur-Yvette, France). Counts were corrected for quenching and converted to DPM, the blank (cocktail only) was subtracted. A decision threshold was used to distinguish detectable radioactivity from background. The normalized whole-blood signal was calculated for each sampling time as: %ID (Injected Dose)/mL = 100 × [(background-corrected DPM in the aliquot)/(blood aliquot volume in mL)]/(administered DPM per animal). For technical reasons, no HPLC or LC–MS separation was performed to distinguish intact radiolabeled peptide, radioactively labeled metabolites, and potential free or exchangeable tritium species. Thus, the assay measured total ³H-associated radioactivity, not an analytically validated parent-peptide concentration.

Pharmacokinetic parameters were determined by non-compartmental intravenous bolus analysis using the PKSolver add-in for Microsoft Excel[23], with the linear trapezoidal method. Areas under the observed concentration–time curve were calculated separately for each animal using linear trapezoidal integration from 3 to 90 min. Clearance, volume of distribution, and extrapolated AUC0–∞ were deliberately not reported because radioactivity measurements reflected total tritium-associated signal rather than exclusively intact parent peptide. All values are presented as mean ± SD, with individual mouse values also displayed (Fig. 4B). Significances were calculated using GraphPad Prism 10 software (GraphPad software Inc, San Diego, CA, USA) with two-way ANOVA followed by Sidak’s multiple comparisons test for concentration over time curve or with unpaired t-test for comparison of parameters between both peptides.

### 2.6 In vivo tissues distribution

Similar to pharmacokinetic study, the study was authorized by the French Ministry of National Education, Higher Education and Research (agreement APAFIS#32015) and the experiments were carried out using eight-week-old female inbred C57BL/6J mice (supplied by Janvier Labs, Le Genest-Saint-Isle, France).

A whole-organ biodistribution dataset was obtained at 20 min after intravenous injection for three mice per compound (body weight: 18.02 – 20.00 g). Both peptides were injected intravenously at a dose of 74 kBq/mouse and 0.35 nmol/mouse in 100 µL, as described above. At 20 min after administration, mice were euthanized by intracardiac perfusion of 0.9% NaCl (10 mL per mouse, at a rate of 200 mL/h) under isoflurane anesthesia in oxygen (3% for induction and 1.5% for maintenance, at a flow rate 1.5 L/min), therefore blood was removed from tissues and may not contribute to the observed activity. For the Liquid Scintillation Counting (LSC) analysis of tissue levels, whole-blood and the following organs were collected: brain, lungs, heart, liver, spleen, stomach and its content, small intestine and its content, large intestine and its content, kidneys, spinal cord, spinal bone, and tibialis anterior muscle. The organs were then shredded using a Precellys® (from Ozyme, Saint-Cyr-l’École, France) and the β-radioactivity contained within the whole organs was quantified using LSC. Total organ-associated radioactivity was expressed as percentage of the injected dose (%ID/organ), after accounting for the full homogenate and any sampled fraction, where applicable: %ID/organ = 100 × DPM for the entire homogenized organ / injected DPM.

Data are presented as mean ± SD, and analysis was performed using GraphPad Prism 10 software (GraphPad software Inc, San Diego, CA, USA). Significances were calculated with unpaired t-test. Individual data points have been indicated.

### 2.7 In vivo pharmacodynamic study using pain behavioural tests

These experiments were approved by local Commitee for Ethics in Animal Experimenation and authorized by the French Research Ministry (APAFIS#21819; APAFIS#51418; APAFIS#22134). Experiments were performed on 7-13 week-old (20-25g) male C57BL/6J (Janvier Labs). For the carrageenan-induced model of inflammatory pain, local inflammation was evoked by i.pl. injection in the left hindpaw of 20 µL of 2% carrageenan (Sigma-Aldrich) in 0.9% NaCl. The time-course of paw-flick withdrawal latency from a bath at 46°C (with a cut-off set at 30 s) was measured every 7 to 15 min before CAR injection (baseline), 2.5 h after CAR injection (control inflammation-induced hyperalgesia), and after a single caudal vein i.v. injection of Mamb1, Mamb1-Stab (86.4 µg/kg, 0.35 nmol in 200 µL of NaCl 0.9% + 0.05% BSA for a 25g mouse), diclofenac (12 mg/kg, 0.3mg in 200 µL 0.9% NaCl for a 25g mouse) or corresponding vehicle over 185 min, sometimes followed by additional measurements at 24, 48, 72 and 96h. Bovine serum albumin (0.05%) was added in vehicle to prevent toxin non-specific adsorption. Statistical analyses were performed with GraphPad Prism on the time-course of the anti-hyperalgesic effect and on the total effect calculated as the Area under curve, AUC (Statistical tests used are given in the figure legends).

For the Chronic Constriction Injury (CCI) model of neuropathic pain, a unilateral peripheral mononeuropathy was induced [24]. Briefly, mice were anaesthetized with mixed i.p. ketamine 40 mg/kg + xylazine 5 mg/kg and three chromic gut (5-0) ligatures were tied loosely (with about 1 mm spacing) around the common sciatic nerve. The nerve was constricted to a barely discerning degree, so that circulation through the epineurial vasculature was not interrupted. The time-course of paw-flick withdrawal latency from a bath at 46°C (with a cut-off set at 30 s) was measured every 7 to 15 min before the surgery, to determine a reproducible baseline value after a habituation period, and 15 days after on the sciatic nerve ligated paw that develop a neuropathy-induced hyperalgesia. The time-course of paw flick withdrawal latency was then measured after i.v. caudal vein injection of Mamb1, Mamb1-Stab (both 0.35 nmol in 200 µL per mouse of 25g), morphine (0.31 µmol in 200µL per mouse of 25g) or vehicle (200µL NaCl 0.9% + 0.05 % BSA per mouse of 25g).

Bovine serum albumin (0.05%) was added in vehicle to prevent toxin non-specific adsorption. Statistical analysis was performed with GraphPad Prism on time-course of analgesic effect and on total effect calculated as the Area under curve, AUC (Statistical tests used are given in the figure legends).

### 2.8 Non-GLP (Good Laboratory Practice) toxicity study in rats

This study was undertaken by European Research Biology Center (ERBC, Baugy, France) in accordance with the Directive 2010/63/UE of the European parliament and of the council of 22 September 2010 for the protection of animals used for scientific purposes and the Décret 2013-118. Approval for the site of experimentation: no. G 18-023-01. Project approval reference: APAFIS#25874.

To measure the Maximum Tolerated Dose (MTD), three groups of 3 females each (6- to 8-week-old Sprague-Dawley, Charles River Laboratories France) were i.v. (tail vein) injected with single escalating doses of Mamb1-Stab, up to 3 dose levels (400, 1000 and 4,000 μg/kg). Three days of observation period were allowed after each dosing to evaluate the toxicity, and a necropsy was performed on day 4 after the injection, preceded by blood samples collection under isoflurane anesthesia.

For the Dose Repetitive Finding (DRF) phase, a group of 3 females was treated daily for 7 consecutive days, with the highest dose level of 4,000 μg/kg selected after MTD evaluation. A second group received the vehicle alone (0.9% NaCl) and acted as control. A necropsy was performed on day 8 after the first injection, preceded by blood samples collection under isoflurane anesthesia.

To measure the Maximum Tolerated Dose (MTD), three groups of 3 females each (6- to 8-week-old Sprague-Dawley, Charles River Laboratories France) were i.v. (tail vein) injected with single escalating doses of Mamb1-Stab, up to 3 dose levels (400, 1000 and 4,000 μg/kg). Three days of observation period were allowed after each dosing to evaluate the toxicity, and a necropsy was performed on day 4 after the injection, preceded by blood samples collection under isoflurane anesthesia.

For the Dose Repetitive Finding (DRF) phase, one group of 3 females was treated daily for 7 consecutive days, with the highest dose level of 4,000 μg/kg selected after MTD evaluation. A second group received the vehicle alone (0.9% NaCl) and acted as control. A necropsy was performed on day 8 after the first injection, preceded by blood samples collection under isoflurane anesthesia.

The following investigations were performed: twice daily mortality and morbidity check, clinical signs (including daily observations, as well as functional and observation for neurobehavioral, neurovegetative or psychotropic signs or neurotoxic effects), body weight, food consumption (for DRF only), clinical pathology investigations (including hematology and blood clinical chemistry, for DRF only), organ weights and macroscopic observations (no microscopic examinations were carried out). On the days of scheduled termination, all animals were submitted to a necropsy examination consisting of a detailed macroscopic examination of the carcass including external surface and orifices, injection sites, cranial, thoracic, abdominal and pelvic cavities, their associated organs *in situ*, and any sampled organs or tissues after dissection.

## 3. Results

### 3.1 Stability of Mamb1 in serum

To assess the susceptibility of Mamb1 to proteolytic cleavage, the toxin was incubated for 24h with mouse and human serum at 37°C, and aliquots were collected at different time points for RP-HPLC analysis. As shown in Fig. 1A, the chromatographic profiles were similar in both sera, with a rapid degradation of the native toxin (starred peak), which was almost undetectable after 4h. LC-MS analysis of Mamb1 incubated with human serum further characterized this degradation process (Fig. 1B). Three major degradation products accumulated sequentially, with an initial species eluting at a higher retention time (Fig. 1B, peak A), followed by a second and third species (Fig. 1B, peak B and peak C) at lower retention times, peak C being the only one remaining at 24h. To further characterize the proteolytic degradation profile and identify the cleavage sites generated upon enzymatic degradation, a more detailed mass spectrometric analysis was performed on the fragments A and C, isolated after proteolysis (time point 4h) (Suppl. Fig. 2). Following reduction with TCEP, the resulting fragments were analyzed by MALDI-TOF mass spectrometry and tandem mass spectrometry (MS/MS). This combined approach was used to accurately determine the molecular masses and sequence information of the isolated fragments, thereby enabling the identification of the proteolytic cleavage site and a more precise characterization of the degradation pathway. Upon reduction, MALDI-TOF analysis of peak A did not reveal any fragmentation products, but only a single molecular ion corresponding to the mass of the intact peptide lacking disulfide bonds (Suppl. Fig. 3). This result confirms the loss of a single C-terminal lysine residue, with no additional internal residue cleavage. On the contrary, two fragments were detected after reduction of the disulfide bridges of peak C: fragment F1 (MW 3242.45 Da) corresponding to residues 1–27, and fragment F2 (MW 3049.27 Da) corresponding to residues 29–56 (Suppl. Fig. 4). Trace amounts of fragment F3 (MW 3177.38 Da), corresponding to residues 29–57, and an oxidized form of F1 were also detected (Suppl. Fig. 4 and Suppl. Fig. 5). Collectively, these data indicate a degradation pathway from native Mamb1 involving carboxypeptidases and a trypsin-like activity with the removal of the C-terminal Lys57, a proteolytic cleavage between Arg28 and Asn29, and the concomitant loss of Arg28 (Fig. 1C). Peptide A (MW 6425.7 Da; ΔMW −128 Da) thus corresponded to the loss of the C-terminal Lys residue, whereas peptide B (MW 6415.6 Da; ΔMW −138 Da) was consistent with an internal cleavage accompanied by the loss of an Arg residue. Peptide C, which became the predominant species after 6 h and the only one remaining at 24h (MW 6287.8 Da; ΔMW −265.9 Da), is consistent with the loss of the C-terminal Lys residue associated with internal cleavage plus Arg deletion resulting from the combination of both proteolytic events (Fig. 1B). Indeed, the cleavage between Arg28 and Asn29 lies within the β-turn of toxin’s finger 2 that has been shown to be necessary for Mamb binding to ASICs [22, 25] thus leading to inactive fragments.

**Figure 1:**
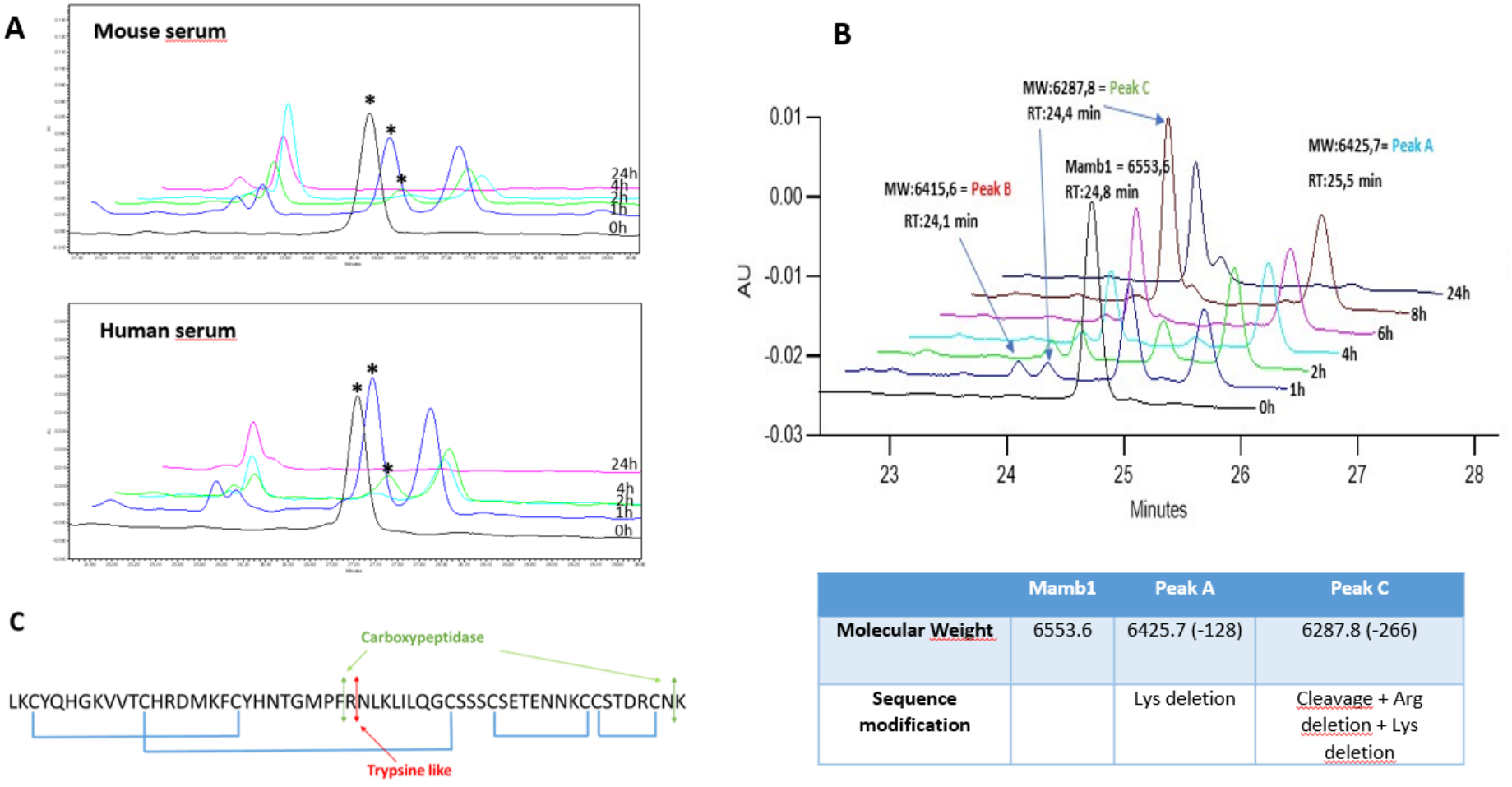
Degradation of Mamb1 in serum and identification of proteolytic cleavage sites. **A**) Chromatogram analysis of Mamb1 (identified with an asterisk) incubated with mouse and human serum. **B**) Chromatogram and Mass analysis of Mamb1 incubated with human serum at 37°C from 0 to 24h identifying the three major peaks sequentially released. **C**) Cleavage sites identified on Mamb1 sequence and peptides mass and sequence modifications associated with the three peaks released.

### 3.2 Synthesis and properties of a Mamb1-Stab analog

In a previous study, we showed that both positions, N29 and K57, can be mutated without significantly altering Mamb1 inhibitory effect on ASIC1a [3]. We drew on this structural and functional data to circumvent the degradation process and improve the serum stability of Mamb1 without affecting its function, thus we designed a stabilized analog (Mamb1-Stab) incorporating two modifications: a C-terminal amidation achieved using a Rink amide resin, and substitution of Asn29 with D-alanine. These modifications were introduced to prevent carboxypeptidase and trypsin proteolytic activities. Mamb1-Stab was synthesized on a 12.5-µmol scale, yielding a highly pure linear peptide, as shown by RP-HPLC analysis (Fig. 2A). The peptide was subsequently subjected to oxidative folding in 100 mM Tris buffer (pH 8.0) containing 500 mM guanidine hydrochloride and a redox couple consisting of reduced glutathione (GSH, 8 mM) and oxidized glutathione (GSSG, 1 mM), allowing the formation of the four native disulfide bonds. The folded toxin was characterized by ESI-MS and analytical RP-HPLC, confirming the expected molecular mass and high purity (Fig. 2B, inset). As expected, Mamb1-Stab displayed markedly improved stability toward proteolytic degradation at 37°C in the serum. No detectable degradation products were observed after up to 48 h of incubation in human serum, demonstrating the complete resistance of the stabilized analogue to serum proteases under the tested conditions (Fig. 2C).

**Figure 2:**
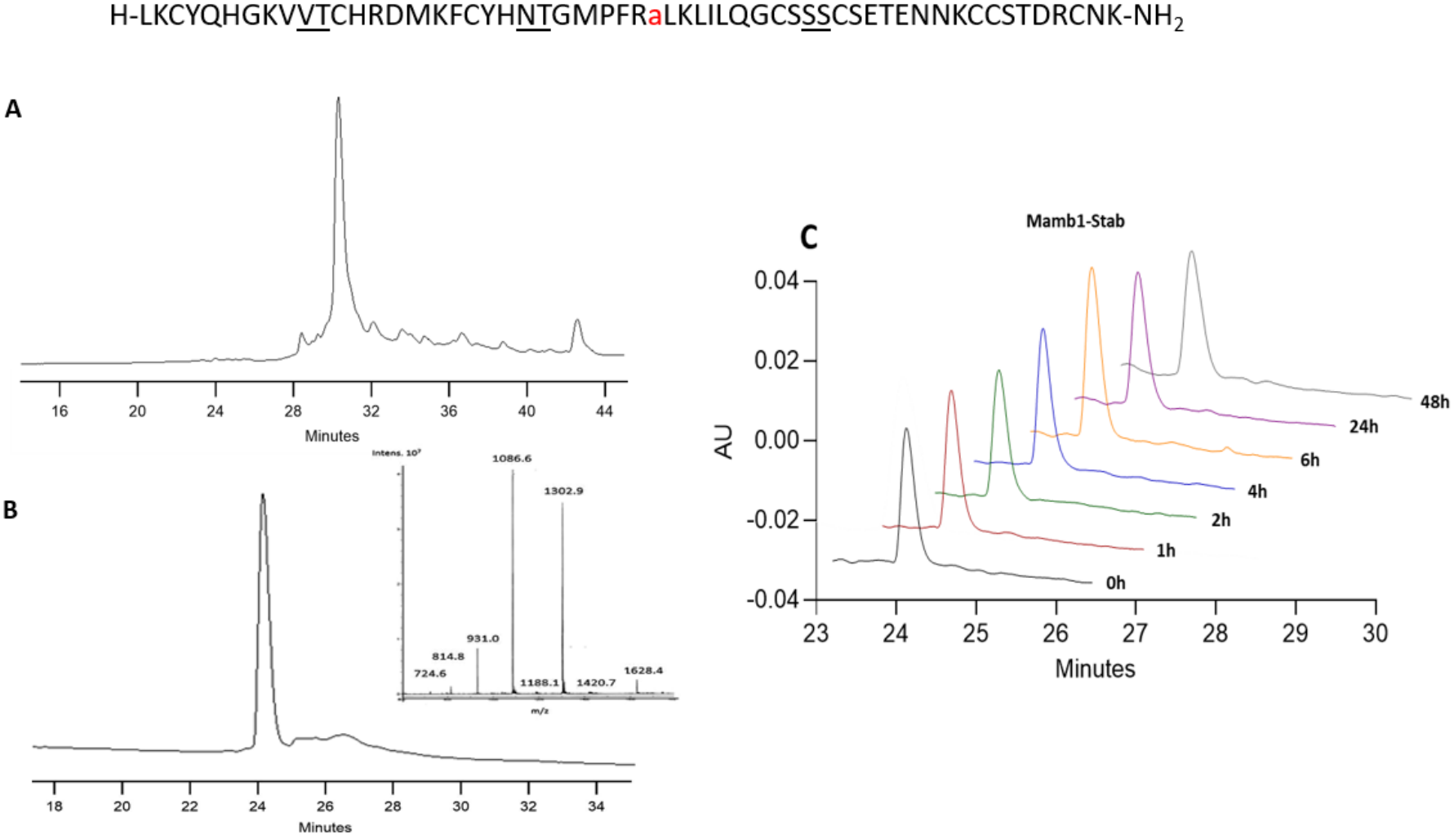
Synthesis and stability of Mamb1-Stab. Mamb1-Stab sequence: underlined amino-acids represent pseudoproline, and the position of D-Ala incorporated during the synthesis is indicated in red. Chromatograms of the reduced **(A)**, and oxidized **(B)** forms and MS analysis of the purified oxidized toxin **(B, inset)**. **C)** Chromatogram analysis of Mamb1-Stab incubated with human serum from t0 to 48h at 37°C.

The Mamb1-Stab has been functionally validated *in vitro* on recombinant rat and human ASIC currents after heterologous expression in *Xenopus* oocytes of ASICs previously shown to be inhibited by Mamb1 [21], *i.e.*, homomeric rASIC1a, hASIC1a and rASIC1b channels, and heteromeric rASIC1a+rASIC2a and hASIC1a+hASIC2a channels. As shown in Fig. 3 and Table 1, Mamb1-Stab remains able to inhibit those ASIC currents with small significant variations or no variation in the IC_50_ values compared to Mamb1.

**Figure 3:**
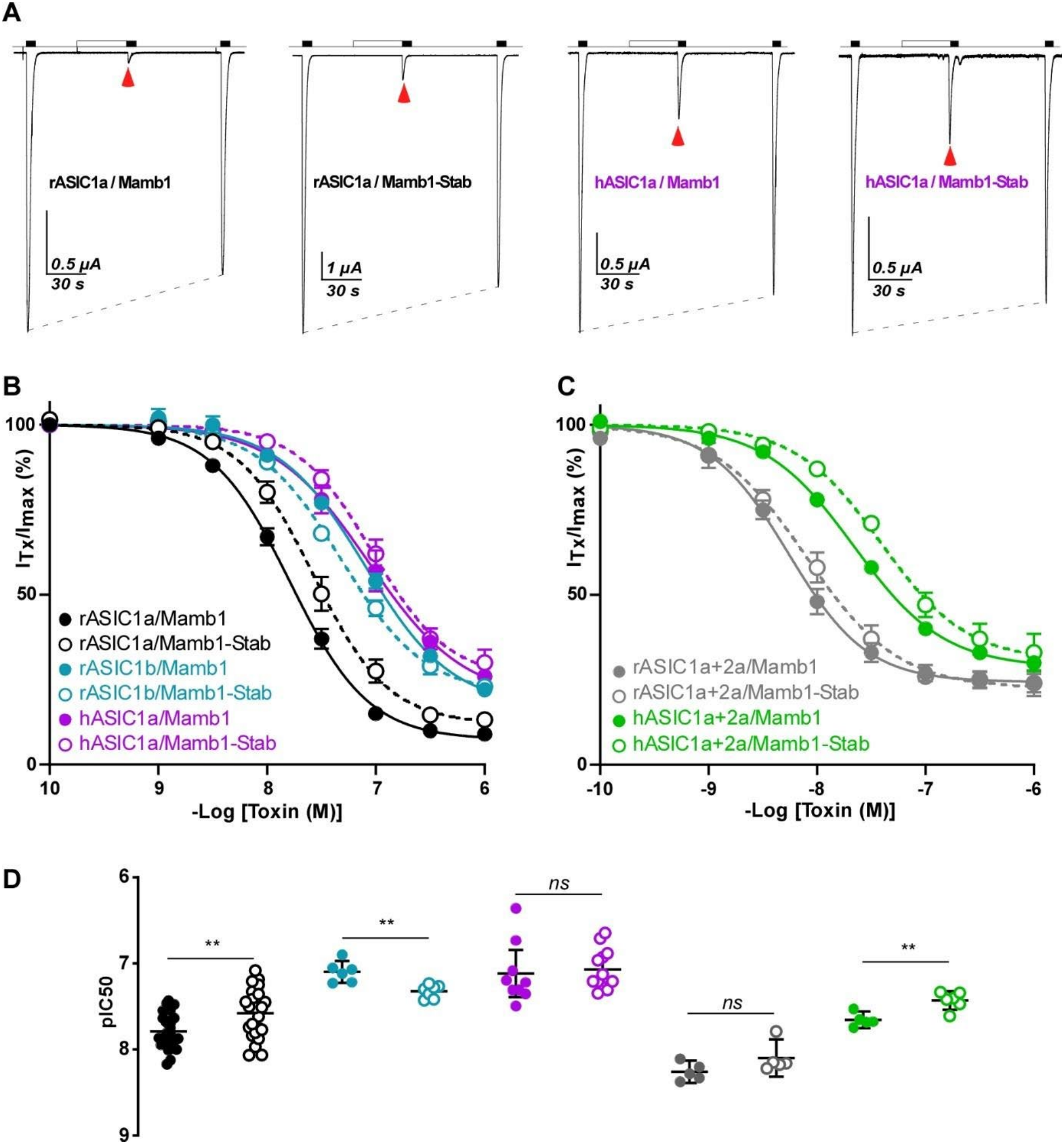
Inhibitory properties of Mamb1-Stab compared to wild-type Mamb1 on heterologously expressed ASIC currents in Xenopus oocytes. **A)** Recordings illustrating inhibition of rat and human homomeric ASIC1a current by 10^-6^ M Mamb1 or Mamb1-Stab applied for 30 seconds at pH 7.4 (white bar) before a pulse at pH 5.0 (black bar). **B-C)** Dose response curves (from 10^-6^ to 10^-10^ M) obtained on ASIC currents resulting from the expression of one ASIC subunits (homomeric channels) or the co-expression of two different ASIC subunits (heteromeric channels) as written in the legend (rat or human subunits expressed, inhibited by Mamb1 or Mamb1-Stab). Mean +/− SEM of normalized current amplitude ratio I_Tx_/I_max_ (%) is plotted against Toxin concentration -Log [Toxin (M)] and fitted by a Hill sigmoid starting from 100% (see Table 1 for parameters). **D)** Statistical analysis of pIC50. Values are reported in Table 1. Unpaired-test: *^ns^* P > 0.05; ** P < 0.01.

**Table 1:** Inhibitory properties of Mamb1-Stab on different rat and human ASICs compared to wild type Mamb1. pIC_50_ Mean values with 95% confidence intervals in brackets and their calculated IC_50_ (= 10-pIC_50_) of the inhibition of ASICs currents by wild-type Mamb1 and its stabilized Mamb1-Stab variant. Asterisks indicate a statistically significant difference compared with wild-type Mamb1 (Unpaired t test: ns P > 0.05, ** P < 0.01). Hill slopes (value with confidence intervals 95%) were calculated from the mean dose-response curves shown in Figure 1B-C.

| **Peptides** | **pIC<sub>50</sub>** | **IC<sub>50</sub> (nM)** | **Hill slope** | **Fold-change** |
|---|---|---|---|---|
| rASIC1a/Mamb1 | 7,79 (7.70-7.88) | 16 | 1.2 (1.1 to 1.4) | - |
| rASIC1a/Mamb1-Stab | 7,58** (7.45-7.71) | 26 | 1.3 (1.0 to 1.6) | 1.6 |
| rASIC1b/Mamb1 | 7,10 (6.97-7.23) | 80 | 1.1 (0.9 to 1.3) | - |
| rASIC1b/Mamb1-Stab | 7,33** (7.26-7.40) | 47 | 1.1 (1.0 to 1.3) | 0.6 |
| hASIC1a/Mamb1 | 7,12 (6.84-7.39) | 76 | 1.0 (0.7 to 1.4) | - |
| hASIC1a/Mamb1-Stab | 7,07<sup>ns</sup> (6.92-7.22) | 86 | 1.2 (0.9 to 1.6) | 1.1 |
| rASIC1a-2a/Mamb1 | 8,26 (8.13-8.39) | 6 | 1.2 (1.0 to 1.5) | - |
| rASIC1a-2a/Mamb1-Stab | 8,10<sup>ns</sup> (7.88-8.32) | 8 | 1.0 (0.8 to 1.3) | 1.4 |
| hASIC1a-2a/Mamb1 | 7,66 (7.56-7.75) | 22 | 1.0 (0.9-1.2) | - |
| hASIC1a-2a/Mamb1-Stab | 7,43** (7.32-7.54) | 37 | 1.1 (0.8-1.5) | 1.7 |

### 3.3 In vivo pharmacokinetics of Mamb1 and Mamb1-Stab after i.v. injection in mice

The pharmacokinetic profiles of Mamb1 and its stabilized analogue Mamb1-Stab were investigated following intravenous administration in mice. Both compounds were administered at an identical total molar dose (0.35 nmol/mouse), and whole-blood tritium-associated radioactivity was normalized to the injected radioactive dose (%ID/mL). The dose of 0.35 nmol/mouse was selected because it was previously shown to produce maximal analgesic effects in mouse against inflammatory and neuropathic pain [5].

Mamb1-Stab exhibited higher early circulating radioactivity than Mamb1 during the 10 min period after injection, as illustrated in Figure 4, with observed maximum concentrations (C_max_) of 8.45 ± 0.75 and 4.61 ± 1.41 %ID/mL, respectively (Table 2). These maximum measured concentrations were reached at the earliest available sampling points (T_max_ = 3 min), and no significant differences were observed between the two peptides from 20-90 min after the injection.

**Figure 4:**
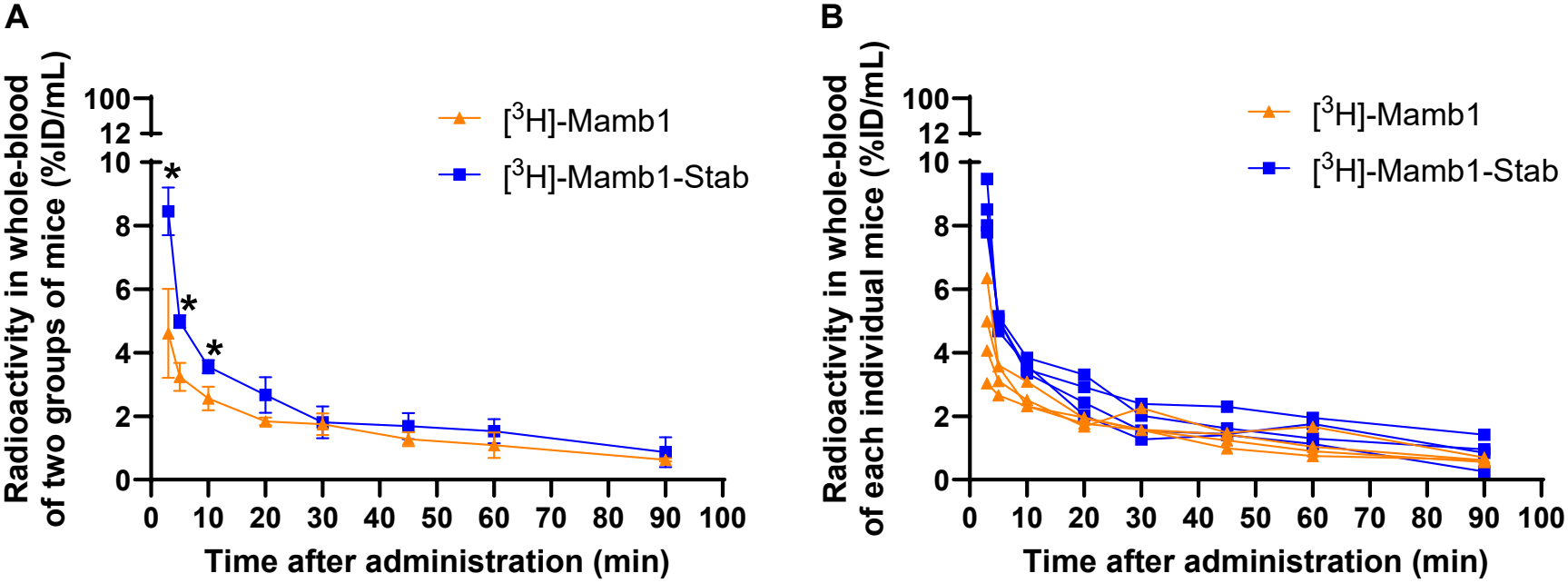
Blood concentration-time profiles following i.v. administration of [^3^H]-Mamb1 and [^3^H]-Mamb1-Stab. Radioactivity was quantified in the blood of four female mice per group over time following i.v. administration of [^3^H]-Mamb1 (in orange) or [^3^H]-Mamb1-Stab (in blue) both at 0.35 nmol/mouse. Pharmacokinetic profiles are presented as mean ± SD (**A**) or as individual curves for each of the eight mice (**B**). Statistical analysis was performed using two-way ANOVA followed by Sidak’s multiple comparisons test: * *p* < 0.05. See also Table 2.

**Table 2:** Pharmacokinetic parameters of [^3^H]-Mamb1 and [^3^H]-Mamb1-Stab after i.v. injection in mice. The parameters were obtained using non-compartmental intravenous bolus analysis using the PKSolver add-in for Microsoft Excel [23], with the linear trapezoidal method. Results are presented as the mean ± SD (*n* = 4 mice per group) and analyzed with unpaired t-test; ** *p* < 0.01. T_1/2 fast_: distribution half-life. T_max_: time to reach C_max_. C_max_: maximal plasmatic concentration. AUC_0-t_: observed area under curve. MRT: mean residence time.

|  | [<sup>3</sup>H]-Mamb1 |  | [<sup>3</sup>H]-Mamb1-Stab |  |  |
|  | **Mean** | **SD** | **Mean** | **SD** | ***p*-value** |
|---|---|---|---|---|---|
| Elimination rate (min<sup>-1</sup>) | 0.018 | 0.001 | 0.020 | 0.013 | 0.8050 |
| T<sub>1/2</sub> (min) | 38.090 | 2.017 | 44.578 | 20.816 | 0.5578 |
| T<sub>max</sub> (min) | 3.000 | 0.000 | 3.000 | 0.000 | N.A. |
| C<sub>max</sub> (%ID/mL) | 4.614 | 1.409 | 8.450 | 0.750 | ** 0.0030 |
| AUC<sub>0-t</sub> (%ID/mL.min) | 147.447 | 22.250 | 216.080 | 25.002 | ** 0.0063 |
| MRT<sub>0-t</sub> (min) | 30.347 | 3.188 | 27.508 | 4.510 | 0.3436 |

As a consequence, the area under the concentration–time curve over the observation interval (AUC_0-t_) was 46% higher for Mamb1-Stab than for Mamb1 (216.08 ± 25.00 *versus* 147.45 ± 22.25 %ID/mL.min, Table 2), showing greater systemic exposure to Mamb1-Stab-associated radioactivity during the investigated period.

Exploratory analysis of the terminal decline in radioactivity between 30 and 90 min yielded similar apparent elimination rate constants of 0.020 ± 0.013 min⁻¹ for Mamb1-Stab and 0.018 ± 0.001 min⁻¹ for Mamb1, corresponding to apparent half-lives (T_1/2_) of 44.58 ± 20.82 and 38.09 ± 2.02 min, respectively (Table 2). Although Mamb1-Stab displayed a numerically longer apparent half-life, the substantial interindividual variability, particularly in the Mamb1-Stab group, precluded a robust conclusion regarding prolonged elimination.

The mean time of observed blood radioactivity (MRT, mean residence time), calculated over the 3-90 min sampling interval, was similar between Mamb1-Stab and Mamb1 (27.51 ± 4.51 *versus* 30.35 ± 3.19 min, respectively, Table 2), suggesting no marked difference in the temporal distribution of measured blood radioactivity over this interval.

Overall, these findings indicate increased early systemic exposure to Mamb1-Stab -associated radioactivity compared with Mamb1, although they do not provide conclusive evidence of prolonged elimination or residence of the intact stabilized peptide. Because chromatographic separation of parent compounds and radiolabeled metabolites were not performed, these parameters reflect the apparent kinetics of total tritium-associated radioactivity rather than parent-specific pharmacokinetics.

### 3.4 Biodistribution of Mamb1 and Mamb1-Stab in mice after i.v. injection

At 20 min after the i.v. injection, a broad distribution pattern of organ-associated radioactivity is observed. However, a predominant measured organ-associated radioactivity was found in the kidneys and liver (Figure 5), with significantly higher values associated with Mamb1-Stab. Whole-kidney radioactivity was 47.43 ± 6.14 %ID/organ in Mamb1-Stab-injected mice *versus* 28.62 ± 4.00 %ID/organ in Mamb1-injected mice (Mamb1-Stab/ Mamb1 ratio 1.66; +65.7%) (Table 3). Whole-liver radioactivity was 21.95 ± 3.05 *versus* 8.86 ± 1.68 %ID/organ (ratio 2.48; +147.9%). Splenic values were 1.20 ± 0.46 *versus* 0.30 ± 0.02 %ID/organ, also significantly higher for Mamb1-Stab, while other organ activities were closer between groups (Figure 5 and Table 3).

**Figure 5:**
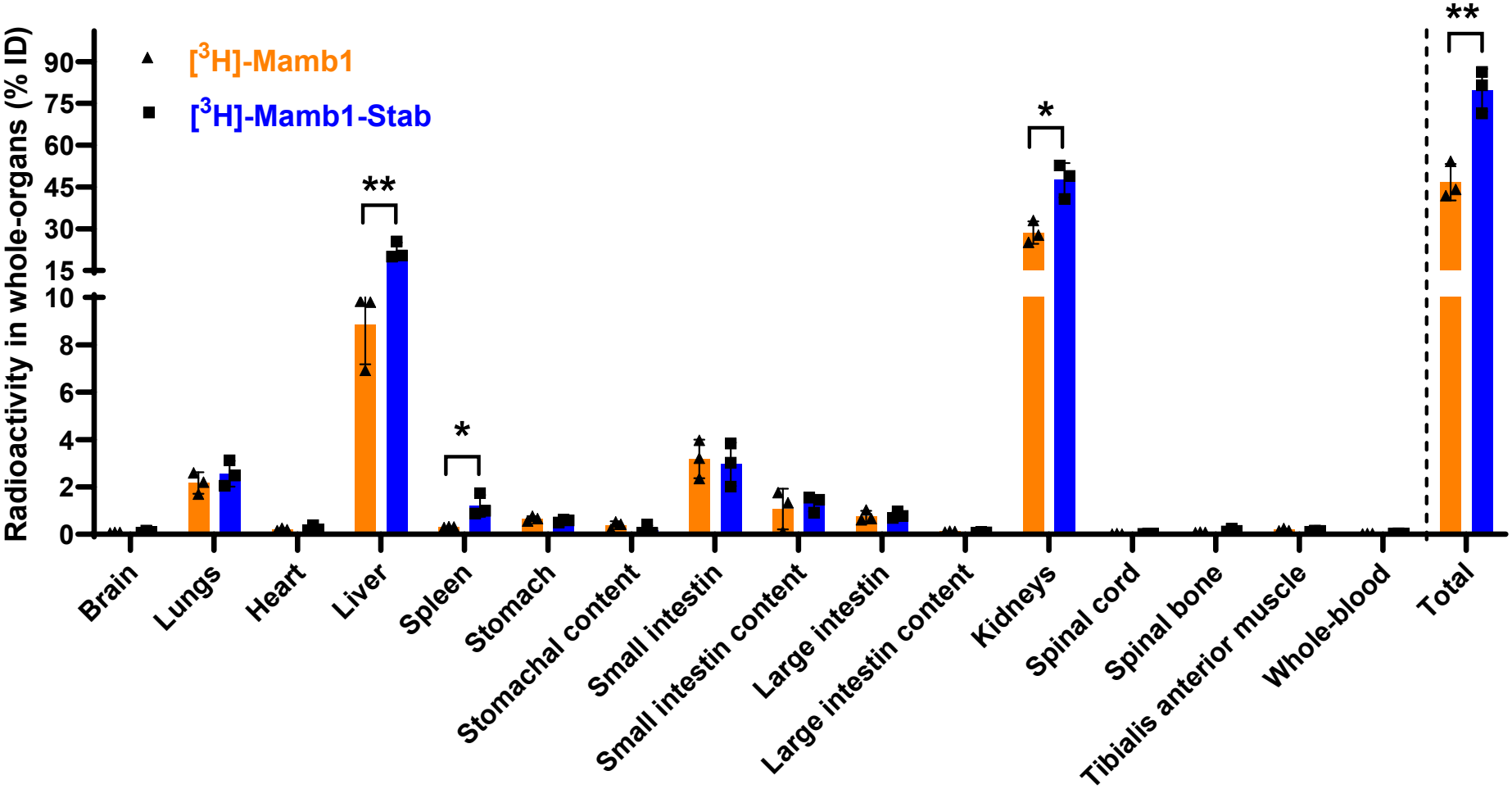
Biodistribution of [^3^H]-Mamb1 and [^3^H]-Mamb1-Stab twenty minutes after i.v. administration. Data are presented as the mean ± SD percentage of the administered dose measured in each organ 20 min after the i.v. administration of [³H]-Mamb1 (in orange) or [³H]-Mamb1-Stab (blue) both at 0.35 nmol/mouse. The “whole blood” values were extrapolated from the pharmacokinetic data obtained in the cohort of mice in Fig. 4, rather than directly measured in the animals used for organ biodistribution, as their blood was removed by perfusion prior to organ collection. Total values represent the cumulative organ-associated and blood radioactivity. Statistical analysis was performed using Unpaired t-test: * *p* < 0.05, ** *p* < 0.01; *n* = 3 mice per group. See also Table 3.

**Table 3:**
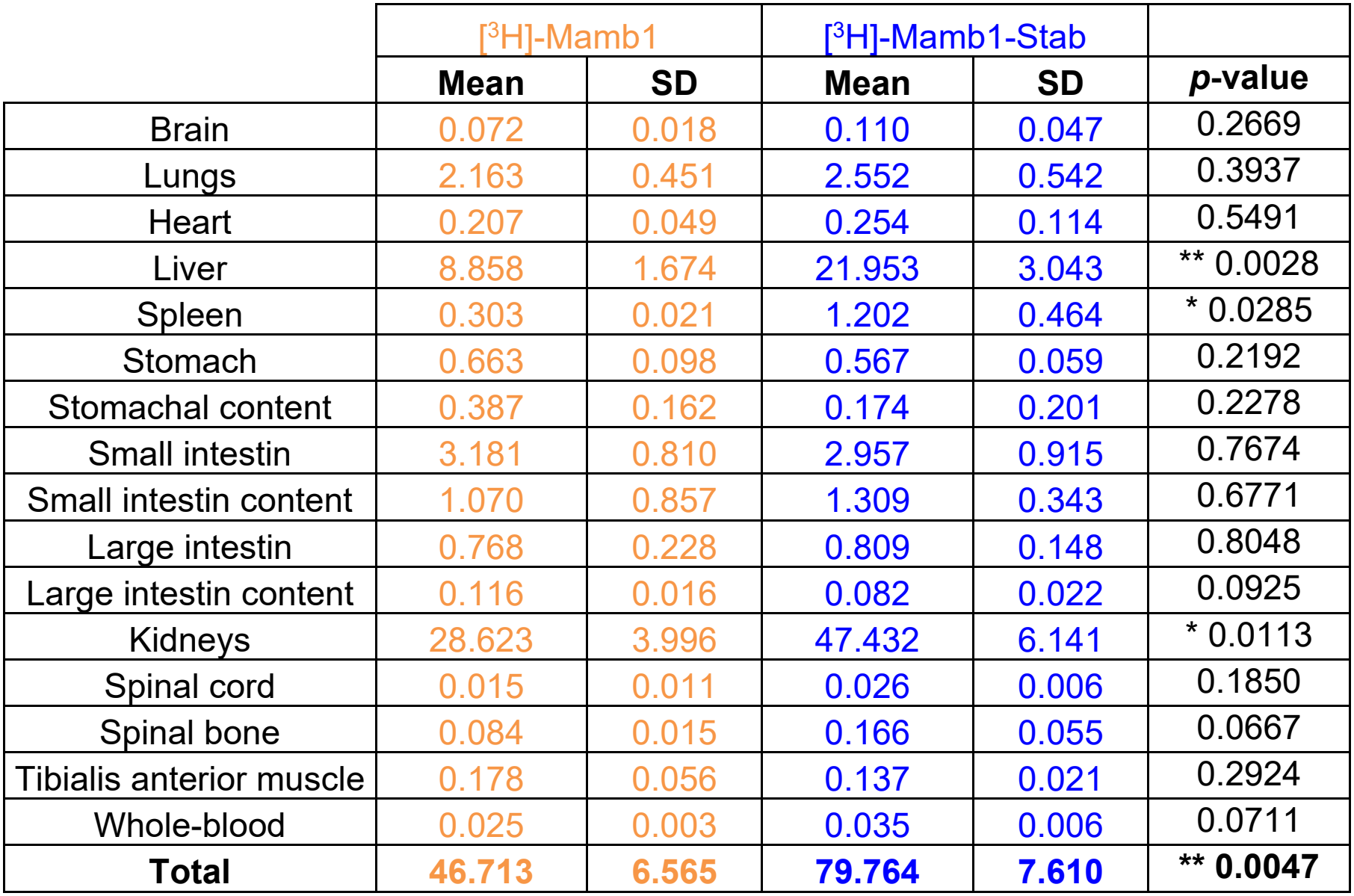
Quantitative biodistribution of [^3^H]-Mamb1 and [^3^H]-Mamb1-Stab in whole organs twenty minutes after i.v. administration in mice. Data are presented as the mean ± SD percentage of the administered dose recovered in each tissue 20 min after the i.v. administration of [³H]-Mamb1 (in orange) or [³H]-Mamb1-Stab (blue). The “whole blood” values were extrapolated from the pharmacokinetic data obtained in the cohort of mice in Fig. 4, rather than directly measured in the animals used for organ biodistribution, as their blood was removed by perfusion prior to organ collection. Total values represent the cumulative organ-associated and blood radioactivity. Statistical analysis was performed using Unpaired t-test: * *p* < 0.05, ** *p* < 0.01; *n* = 3 mice per group.

The magnitude and direction of these organ-level differences provide an exploratory distribution signal suggesting that the higher early plasma exposure of Mamb1-Stab may additionally favor greater initial tissue delivery.

### 3.5 In vivo analgesic properties of Mamb1 vs Mamb1-Stab after i.v. injection in mice

Peripheral Mamb1 effects have been previously described against inflammatory and neuropathic pain after i.v. injection in mouse models, involving inhibitory effects on ASIC1a and ASIC1b-containing channels known to be expressed by sensory neurons [5]. Mamb1-Stab effects have thus been tested in similar pain models with two purposes: (1) to determine whether the Mamb1-Stab analog retains the analgesic activity of Mamb1 and (2) to determine whether there is any gain of function (GOF) *in vivo* associated with the improved serum stability of Mamb1-Stab.

In the carrageenan-induced model of inflammatory pain, the i.v. injection of 0.35 nmol/mouse of Mamb1 and Mamb1-Stab produced the same effect with similar kinetics, namely reversing thermal hyperalgesia, an effect that persists throughout the 2 h and 40 min of the kinetic study (Fig. 6). The effect is still significant after 24h (Suppl. Fig. 7) but no more afterwards, as previously described [5]. Interestingly, this anti-hyperalgesic effect is the same that the one of the non-steroidal anti-inflammatory drug (NSAID) diclofenac widely used to treat inflammatory pain. The Mamb1-Stab analog thus appears to retain the same analgesic activity than Mamb1 in this inflammatory pain model, with a long-lasting reversal of hyperalgesia following a single i.v. injection. However, no GOF on the duration of the effect was observed with this test since Mamb1 already exhibits a long-term anti-hyperalgesic effect.

**Figure 6:**
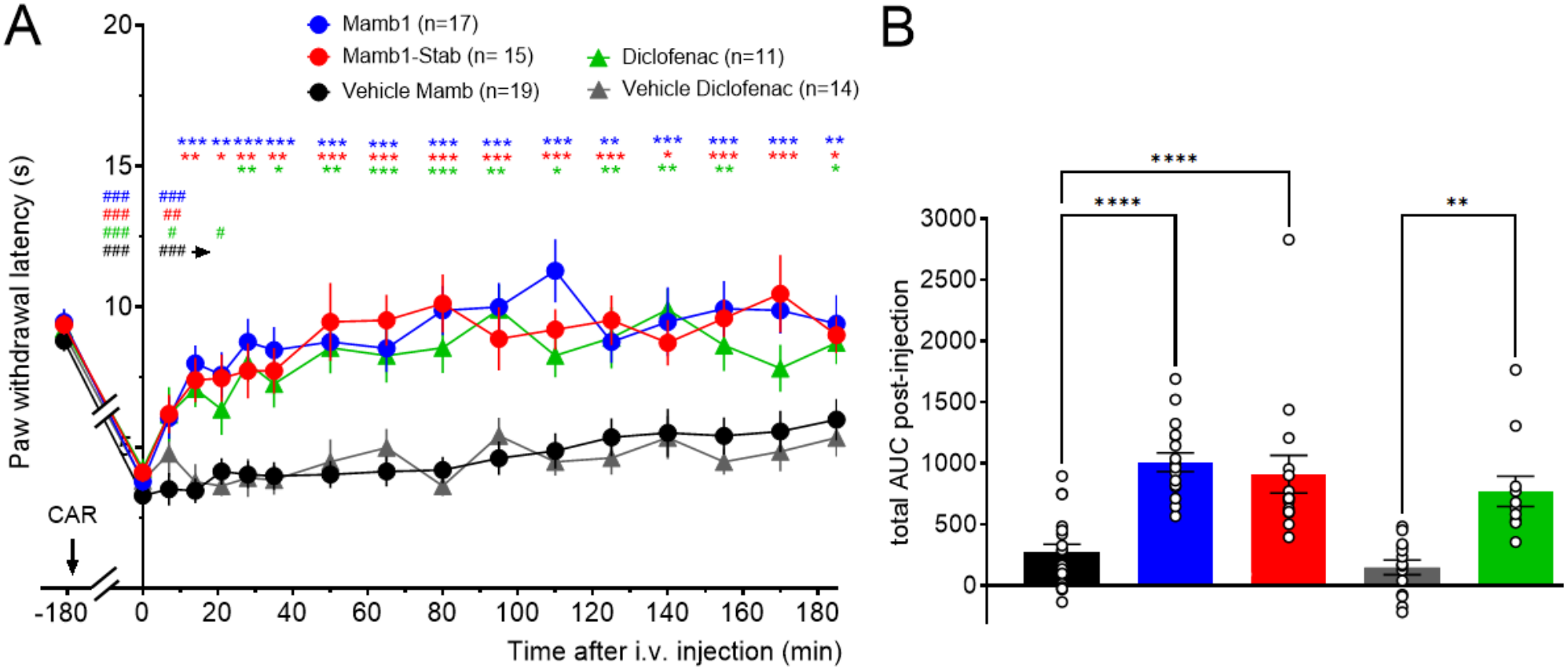
Similar anti-hyperalgesic time-course and total effect of Mamb1-Stab and Mamb1 following i.v. injection in an inflammatory pain mouse model. **A)** Left hindpaw withdrawal latency (s) from a heated bath at 46°C was repetitively mesured during 3 h and plotted as a function of time after the toxin i.v. injection (min). After that a reproducible baseline value was obtained after a habituation period (point at −180 min), 2% carragenaan solution (NaCl 0.9%) was intraplantarly injected in the hindpaw to induce a local inflammation (CAR). After 2.5 h, the inflammation-induced hyperalgesic control paw latency was measured, before a caudal i.v. injection of tested compounds or corresponding vehicles was performed at t=0. Vehicle: 0.9% NaCl for Diclofenac and 0.9% NaCl + 0.05% BSA for Mamb1 and Mamb1-Stab. *: p<0.05, **: p<0.01, ***: p<0.005 vs vehicle, two-way Anova + Tukey post-hoc test; #: p<0.05, ###: p<0.005 vs baseline (−180 min), two-way Anova + Dunett post-hoc test, symbols shown in the colour corresponding to the data they applied to. Every point for the two vehicles remained significant (## to ###) during the 3-hour duration of the experiment (not shown after the point at 7min). B) Total anti-hyperalgesic effect (Area under curve, AUC) after i.v. injection. ****: p<0.001 one-way Anova + Tukey post-hoc test for two-by-two comparisons. Mamb1, Mamb1-Stab and Diclofenac were not significantly different one from the other. Same n values and color code legend than in A.

The analgesic potential of Mamb1-Stab was then tested by i.v. injection in a mouse model of neuropathic pain (CCI model of sciatic nerve ligation) where 0.35 nmol/mouse of Mamb1 was previously shown to induce a transient analgesic effect comparable to the one of morphine [5]. As shown in Figure 7A, Mamb1-Stab i.v.-injected 15 days after the surgical induction of sciatic neuropathy induced a significantly more sustained analgesic effect than Mamb1 or even Morphine, particularly after 60 min. The effect remained nearly maximal 157 min after the injection whereas Mamb1 and Morphine effects have nearly disappeared. The total analgesic effect (AUC, Fig 7B) of Mamb1-Stab during this experiment (on the total duration of 157 min) is thus increased by 57% and 66% compared to Mamb1 and Morphine, respectively. Mamb1-Stab therefore exhibits an *in vivo* GOF in this experiment by producing a longer lasting effect.

**Figure 7:**
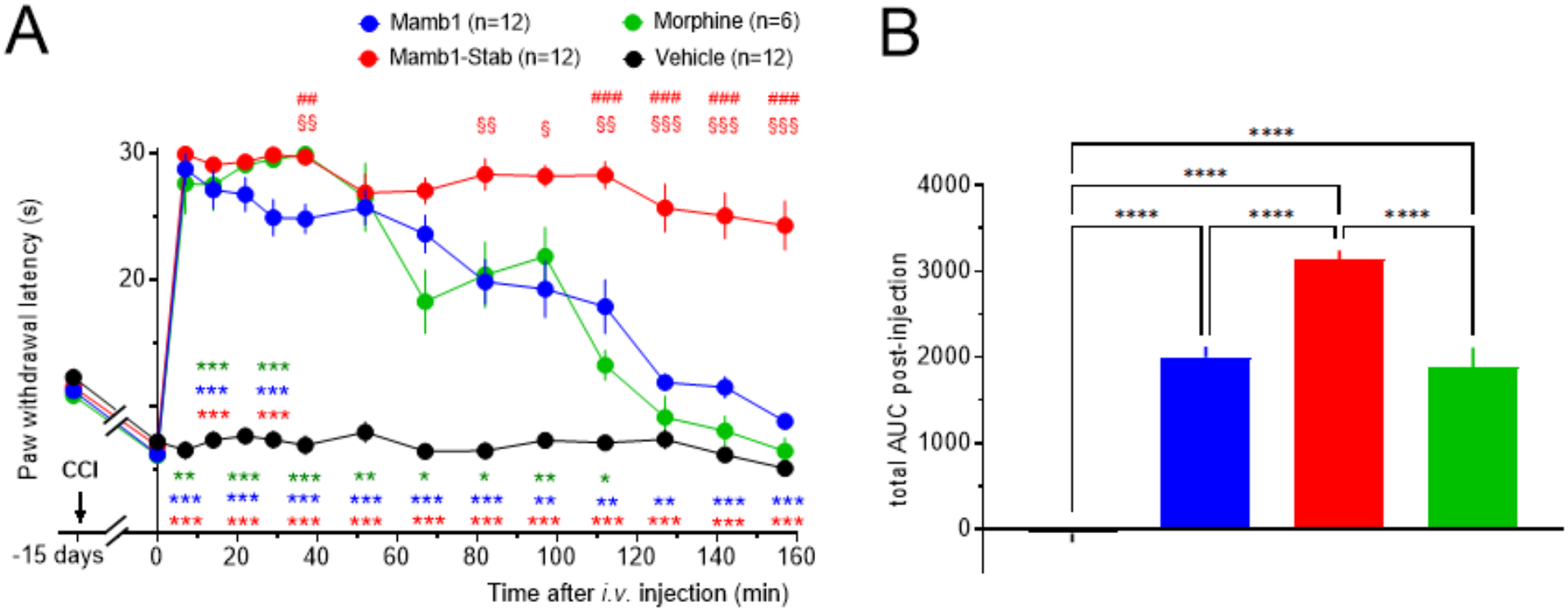
Mamb1-Stab has a prolonged analgesic effect compared to Mamb1 and Morphine following i.v. injection in the CCI mouse model of neuropathic pain. **A)** Left hindpaw withdrawal latency (s) from a 46°C heated bath was repetitively measured during 157 min and plotted as a function of time after the toxin i.v. injection (min). After that a reproducible baseline value was obtained after a habituation period (point at −15 days), a chirurgical procedure was performed to realize a chronic constriction injury (CCI) on the sciatic nerve. After 15 days, the neuropathy-induced hyperalgesic control paw latency was measured, before performing a caudal i.v. injection of tested compounds or corresponding vehicles at t=0. Vehicle: 0.9% NaCl + 0.05% BSA. *: p<0.05, **: p<0.01, ***: p<0.005 vs vehicle; ##: p<0.01, ###: p<0.005 vs Morphine; §§: p<0.01, §§: p<0.005 vs Mamb1, two-way Anova + Bonferroni post-hoc test, symbols shown in the color corresponding to the data they applied to. **B)** Total analgesic effect (Area under curve, AUC) after i.v. injection. **: p<0.01, ****: p<0.001, one-way Anova + Bonferroni post-hoc test for two by two comparisons. Mamb1 and Morphine were not significantly different. Same n values and color code legend than in A.

### 3.6 Non-GLP toxicity study of Mamb1-stab after i.v. injection in rats

A preliminary non-GLP toxicity study has been conducted in female Sprague Dawley rats after i.v. administration of Mamb1-Stab. The study was composed of two phases: the first phase was to determine the Maximum Tolerated Dose (MTD) of Mamb1-Stab after a single i.v. administration of increasing dose levels, whereas the objective of the second phase of Dose Range Finding (DRF) was to determine the range of doses suitable for repeated daily injections of Mamb1-Stab for 7 consecutive days.

Three doses were tested to determine the MTD, corresponding to 5, 10 and 50 times the dose injected in mice in previous experiments (0.35 nmol/mouse corresponding to 86 µg/kg) and inducing a maximal analgesic effect [5]. No mortality, clinical signs, or neurotoxic effects were observed, and no changes in body weight at the 3 doses tested (400, 1,000 and 4,000 μg/kg; Fig. 8A, Suppl. Table 1). At necropsy, no organ weight changes or macroscopic findings were observed (Fig. 8A, Suppl. Table 1), showing that Mamb1-Stab, at 50 times the dose inducing the maximal analgesic effects *in vivo*, was devoid of any toxic effects, even in liver and kidney, which has been found to retain the majority of Mamb1-Stab 20 min after i.v. injection (Fig. 4). Based on the results obtained, the MTD was not reached, due to the limited amount of Mamb1-Stab peptide available for testing higher doses. The highest dose level to be tested in the DRF phase was thus set at 4,000 μg/kg (approximately 50-fold the pharmacologically active dose). No mortality, clinical signs or neurotoxic effects, and no effect on body weight or food consumption (Fig. 8B-C, Suppl. Tables 2-3) was observed after repeated daily injections during one week, nor no relevant changes in clinical pathology parameters and at necropsy (not shown). On day 8, changes in hematology parameters observed were similar to fluctuations in controls, sporadic, due to individual changes and/or of a magnitude of change commonly observed in rats under similar study conditions and therefore were considered unrelated to administration of Mamb1-Stab (not shown).

**Figure 8:**
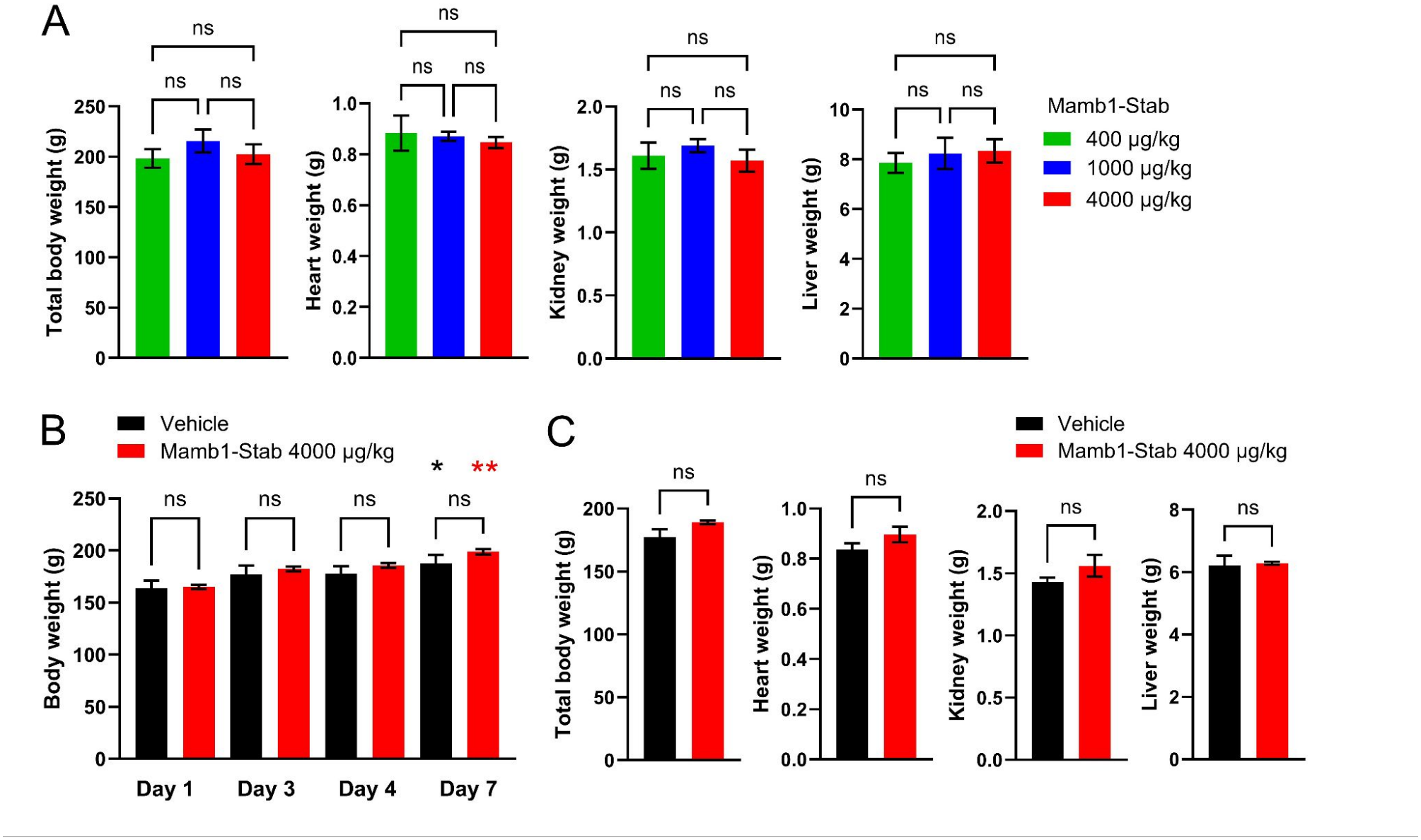
Non-GLP toxicity study in rats showing no effect on body and organ weights of i.v. injected Mamb1-Stab. **A)** Maximal Tolerated Dose (MTD) determination -Body and organ weights 4 days following a single intravenous injection of Mamb1-Stab at 400, 1,000 or 4,000 µg/kg. Mean +/− SEM (n=3). No significant changes were observed between doses (one-way ANOVA; Tukey’s multiple-comparison test). See also table 4. **B)** Dose Repetitive Finding (DRF) -Body weight changes induced by seven daily consecutive i.v. administrations of Mamb1-Stab. Mean +/− SEM (n=3). No significant changes were observed vs daily injections of vehicle; *: p<0.05, **: p<0.01 vs day 1 (two-way ANOVA; Tukey’s multiple comparison test). See also Table 5. **C)** Dose Repetitive Finding (DRF) -Terminal body and organ weights after seven daily consecutive i.v. administrations of Mamb1-Stab. Mean +/− SEM (n=3). No significant changes were observed vs vehicle injection (unpaired t-test). See also Table 6.

Based on the results obtained, it can be concluded that Mamb1-Stab is well tolerated when administered daily for 7 consecutive days at 4,000 μg/kg/day (approximately 50-fold the pharmacologically active dose) by the intravenous route in rats.

## 4. Discussion

### 4.1 Stability of Mamb1

LC-MS analysis of Mamb1 incubated in serum revealed a series of proteolytic cleavages consistent with the activities of carboxypeptidase and trypsin, ultimately leading to an internal cleavage between Arg28 and Asn29, together with the removal of the Arg28 and C-terminal Lys57 residues. By this degradation process, Mamb1 would disappear from plasma within 4h, whereas inactive degradation fragments would be formed because the Arg28–Asn29 cleavage site is located within the β-turn of finger 2, a region that plays a major role in Mamb1–ASIC1a interactions [3, 22, 25]. These findings therefore suggest that proteolytic instability in serum, and certainly in tissues, may represent a major limitation to the *in vivo* activity of native Mamb1, as suggested also by the fast decrease of blood radioactivity associated with Mamb1 after a bolus i.v. injection in mice. Contrary to Arg28, which is critical for Mamb1 function, we showed that the N29A and K57A mutations in Mamb1 had a very limited effect on its affinity for ASIC1a [3], which suggests that these positions could be used for engineering purposes without significantly affecting the binding of Mamb1 to ASIC1a. Thus, to protect Mamb1 from proteolytic degradation and potentially improve its *in vivo* stability and biological activity, we introduced two targeted modifications: substitution of Asn29 with D-alanine to prevent cleavage by trypsin, and amidation of the C-terminal Lys57 residue to protect the peptide from carboxypeptidase-mediated processing. As expected, the resulting analogue, Mamb1-Stab, displayed markedly enhanced resistance to proteolytic degradation whereas fully retaining its functional activity profile toward recombinant ASIC channels *in vitro*, supporting the validity of this stabilization strategy. As a result, the fast decrease of blood radioactivity associated with Mamb1-Stab after a bolus *i.v.* injection in mice is slowed down compared to Mamb1 (Fig. 4A).

### 4.2 PK and Biodistribution of Mamb1 and Mamb1-Stab

To our knowledge, this pilot study provides a first direct exploratory head-to-head comparison of early whole-blood tritium-associated exposure and whole-organ distribution for mambalgin-1 and its specific stabilized analogue Mamb1-Stab after intravenous dosing in mice. Earlier studies established the analgesic actions of mambalgins, including after systemic administration, and characterized their interaction with ASIC channels [2, 5, 22, 25]. Those findings provide pharmacodynamic and structural context but do not establish the comparative radiotracer kinetics described here. However, our results are not a parent-specific pharmacokinetic characterization of Mamb1.

Mamb1-Stab showed a greater normalized circulating radioactive signal during the early observation window (3 to 10 min), with a 46% higher AUC_0-t_ compared to Mamb1. This significantly higher blood radioactivity of Mamb1-Stab at 3, 5, and 10 min after i.v. injection (Fig. 4A) is consistent with a greater persistence of intact/circulating tracer, and a restricted extravascular distribution of an intact stable peptide, as opposed to Mamb1 more rapid apparent distribution likely driven by early catabolism generating smaller, more diffusible labeled species. The convergence of both peptide’s terminal half-lives suggests that once catabolized, the tritium label still in blood follows a common downstream elimination pathway independent of the parent peptide’s stability. However, in this experiment, measuring the total blood radioactivity doesn’t allow to distinguish between intact radioactive peptides from catabolites still linked to ^3^H, but the very rapid, highly significant early divergence at 3, 5 and 10 min is fully consistent with differential degradation rate in blood.

Following its exit from the blood compartment, radioactivity is found associated with a broad range of organs 20 min after both [^3^H]-Mamb1 and [^3^H]-Mamb1-Stab *i.v.* injection. Mamb1-Stab shows a higher total organ retention particularly in kidneys, liver and spleen, the organs classically responsible for handling intact peptides, and nearly two-time higher total recoverable radioactivity overall, which are both consistent with a peptide that has remained substantially intact versus Mamb1 that has been catabolized into diffusible/excreted fragments that escape the measurable tissue pool. Small/mid-sized peptides are typically cleared by glomerular filtration followed by proximal tubular reabsorption, where they’re retained and progressively catabolized intracellularly [26]. An intact, protease-resistant peptide like Mamb1-Stab is a good substrate for this pathway and will accumulate there as intact/near-intact material awaiting intracellular processing. If Mamb1 is substantially degraded in serum before reaching the kidney, it would show similar renal handling but because less intact peptide-sized substrate is left in circulation to filter and retain, it would show less accumulation. Similarly, hepatic uptake (via scavenger receptors, specific receptors depending on peptide structure, or non-specific pinocytosis; [27, 28]) generally captures intact peptide from the circulation, without excluding hepatocyte surface protease cleavage before uptake. Higher hepatic accumulation for Mamb1-Stab is again consistent with more circulating intact peptide available for uptake. Lungs, heart, GI tract, spinal bone, and muscle show smaller absolute uptake for both peptides regardless of stability, consistent with a rather broad distribution. Of particular pharmacological and therapeutical interest, the absence of capture in brain and spinal cord supports the lack of penetration of the blood-brain barrier by these peptides, as previously proposed [5].

Interpreting the present data in relation to analgesic pharmacodynamics requires particular care. The inhibitory potency of the two peptides is the same, but residence time, tissue access, receptor occupancy, and the time course of local peptide exposure are also important parameters [29, 30]. Although these two peptides are very similar, it cannot be ruled out that the stabilized analogue could differ from Mamb1 in one or more of these properties irrespective of the blood radioactive signal. Proteolysis may reduce the amount of bioactive intact peptide and generate labeled fragments, which are expected to be inactive based on our understanding of the Mamb1 binding [22, 25]. Thus, metabolism itself may play an important role in the relationship between exposure and analgesic response. However, the apparent disposition of total radioactivity cannot substitute for measurement of parent-specific clearance or volume of distribution, which are pharmacokinetic parameters rather than pharmacodynamic endpoints. The observations should be interpreted with additional methodological caution. Sample sizes were small (*n* = 4 for PK and *n* = 3 for biodistribution), the AUC_3–90_ signal is an exploratory interval-specific observation, and the organ comparisons have limited exact-test resolution.

### 4.3 Analgesic in vivo GOF of Mamb1-Stab

*In vivo* analgesic and/or anti-hyperalgesic effects of Mamb1 after a peripheral bolus systemic (i.v.) or local (intraplantar) injection have been already described on several inflammatory, chronic or neuropathic rodent pain models, associated with the inhibition of ASIC1a and/or ASIC1b-containing channels involved in the excitability of sensory neurons [2, 5, 6, 21]. In cutaneous inflammatory models (CAR-induced paw inflammation) as well as in acute and chronic migraine-like cephalic and extracephalic hypersensitivity (Isosorbide dinitrate-induced), a sustained anti-hyperalgesic effect has been documented lasting from several hours up to 24h.

The fast degradation in the serum and the transient pharmacokinetics of Mamb1 in the blood that we show after an i.v. injection raise the question of the mechanism underlying these *in vivo* long-lasting effects on pain sensing, either relying on tissue accumulation of Mamb1 exerting a long-lasting ASIC channels inhibition and/or a transient inhibition according to the pharmacokinetics properties of the peptide but able to induce a long-lasting effect on nociception neuronal mechanisms. When tested on the CAR-induced inflammatory hyperalgesia model, Mamb1-Stab exerts the same long-lasting anti-hyperalgesic effect than Mamb1, thus showing that the peptide modification did not impair the biological effect *in vivo*.

This effect was as potent as the one exerted by diclofenac, a clinical analgesic against inflammatory pain, but no gain of function could be observed with this model, in which Mamb1 already exerts a long-lasting full reversion of the inflammation-induced hyperalgesia. On the CCI neuropathic pain model, the i.v. injection of Mamb1 was shown not only to reverse the CCI-induced hyperalgesia but also to induce a strong analgesic effect as potent as morphine but without involving opioid receptors [5]. In this model of chronic pain, we show here that, whereas morphine and Mamb1 analgesic effects are transient and fully reversed after 160 min, the analgesic effect of Mamb1-Stab remains maximal, clearly showing a GOF of Mamb1-Stab over Mamb1. We propose based on the data shown in this article that this GOF would result from the reduced plasmatic degradation and slower pharmacokinetics of Mamb1-Stab peptide, as well as its greater tissue retention, thus supporting Mamb1-Stab as a peptide with enhanced analgesic properties, at least in animals and particularly against neuropathic pain.

### 4.4 Toxicity

Previous *in vivo* studies have not been associated to any apparent toxicity (death, paralysis, ataxia, seizures) nor motor effect (macroscopic spontaneous behavior and on the accelerated rotarod test) after a bolus i.v. injection of 0.35 nmol/mouse of Mamb1, the dose producing maximal analgesic effects [5]. Results of the non-GLP toxicity study in rats reported here are consistent with the initial data on apparent toxicity and show that Mamb1-Stab has no toxicity even at 50-fold the Mamb1 analgesic maximal active dose when i.v. administered in bolus or after 7 daily consecutive injections.

Interestingly, no blood or organ toxicity was found, even in the organs where Mamb1-Stab has been found to be retained, i.e., the liver and kidneys.

### 4.5 Conclusion

The Mamb1-Stab serum stability, its early blood kinetics and its biodistribution 20 min after injection, together with its GOF in a pain model and its lack of apparent toxicity make this peptide analog of Mamb1 of interest for all pathophysiological situations involving ASIC1a- and ASIC1b-containing channels in animals or humans, such as pain and its anxiety-like associated behaviors [31] or peripheral ischemia [32].

## CRediT authorship contribution statement

GM, PK, DS, EL: **Conceptualization**

NT, MS, MK, AB, GM, PK, AA: **Methodology**

NT, MS, MK, AB, GM, PK, SD, AA, PB, JV, RK, MdS, PS: **Investigation**

NT, MS, MK, AB, GM, PK, AA, JV, PS, DS, EL: **Data analyses and interpretation**

NT, MS, MK, AB, JV, DS, EL: **Writing – original draft**

NT, MS, MK, AB, SD, DS, EL: **Writing – review & editing**

DS, EL: **Supervision**

DS, EL: **Funding acquisition**

## Funding

This work was supported by the Centre National de la Recherche Scientifique (CNRS), the Institut National de la Santé et de la Recherche Médicale (INSERM), the Agence Nationale de la Recherche (ANR-11-LABX-0015-01, ANR-17-CE18-0019 and ANR-22-CE16-0006) and CNRS Innovation.

## Declaration of Competing Interest

The authors declare that they have no known competing financial interests or personal relationships that could have appeared to influence the work reported in this paper.

## Acknowledgments

We thank Drs E. Deval and J. Noël for discussions and comments, V. Friend and V. Thieffin for technical support, and M. Ceravolo and J. Thoral for secretarial assistance. We also thank Drs P. Marino, I. Gitton, S. Mortier, and A. Bouchard from ERBC for the non-GLP toxicity study in rats.

## Appendix A: Supporting information

**Suppl. Fig. 1:**
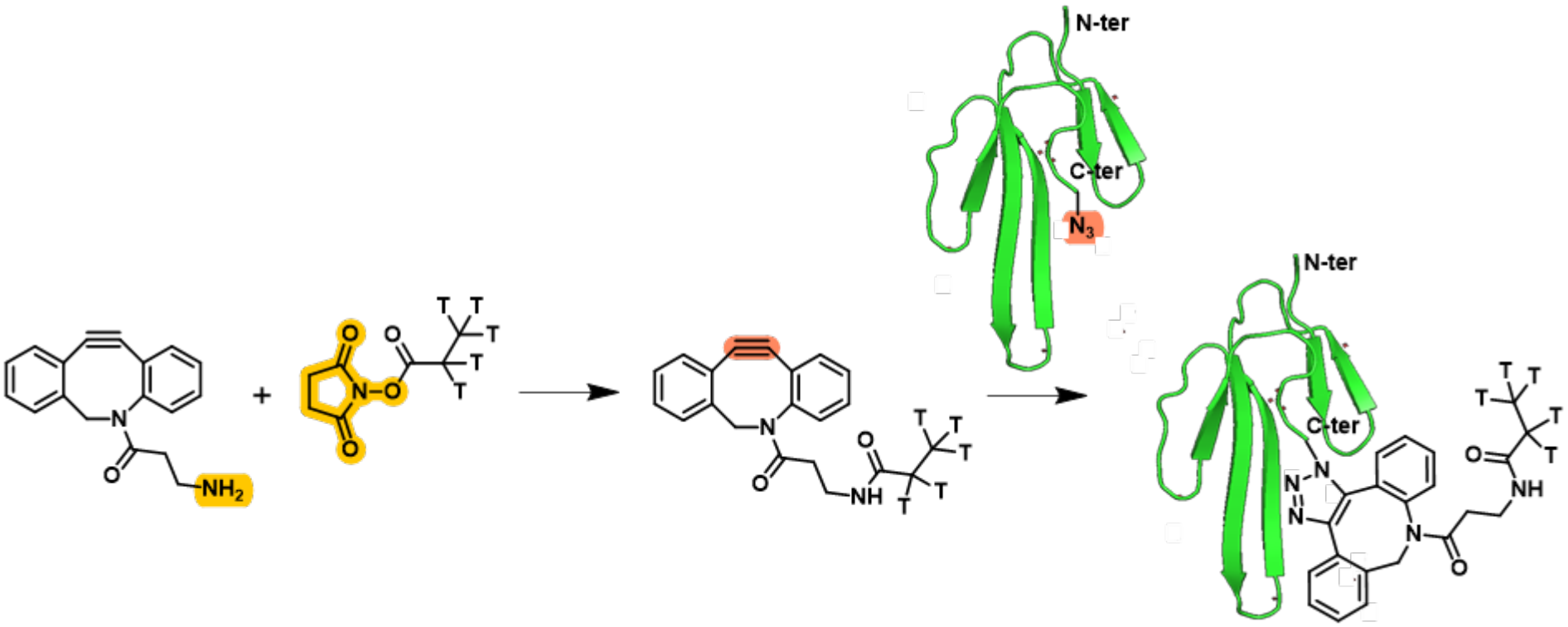
Tritiation process of Mamb1 and Mamb1-Stab toxins using a SPAAC reaction. In green the Mamb1 structure, T represents tritium molecules on the labeled propionate

**Suppl. Fig. 2:**
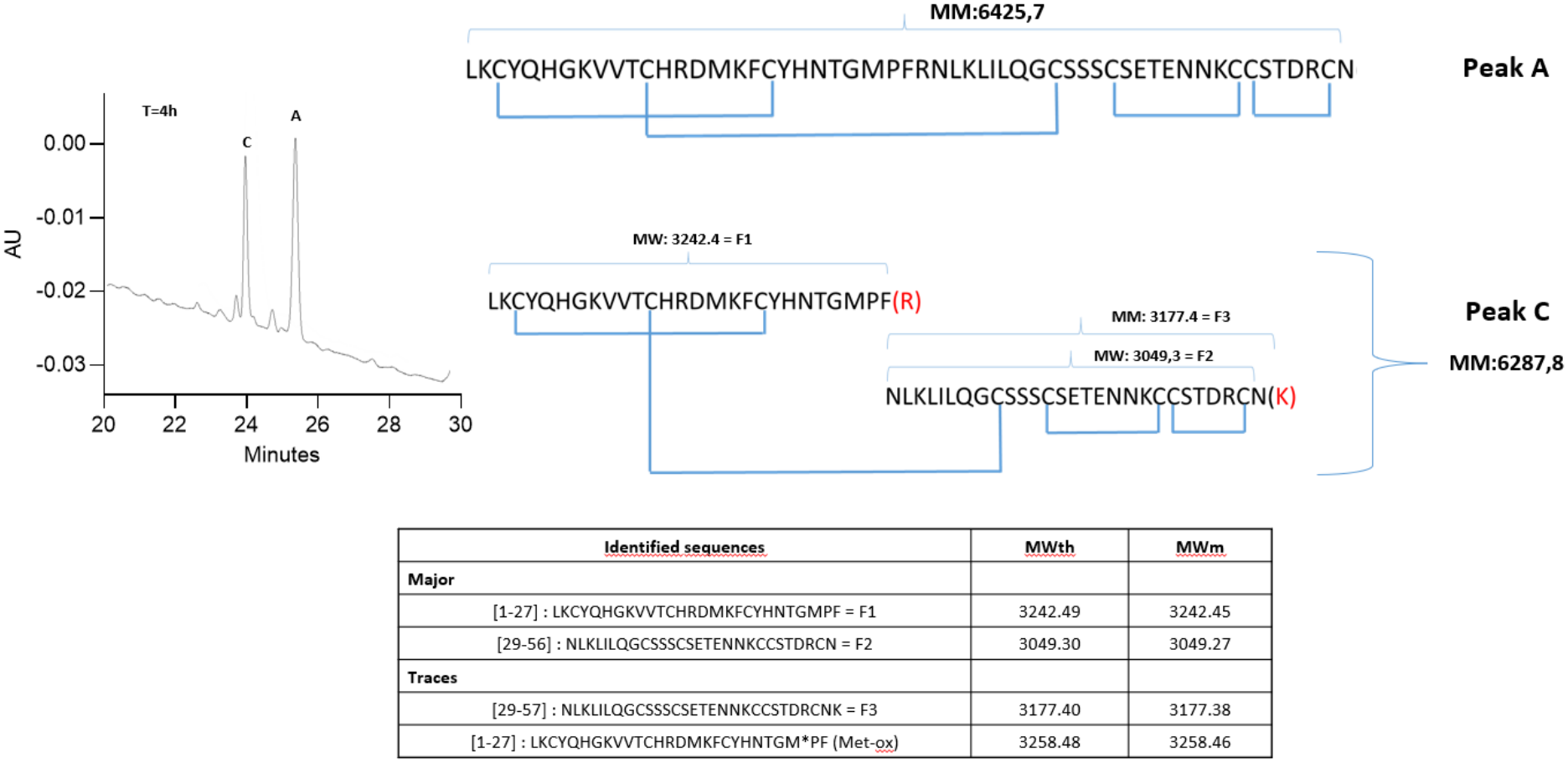
LC-MS analysis of Mamb1 after 4h in human plasma. Sequences of the Peaks A and C and mass analysis confirming the proteolytic cleavage observed. MWth: theoretical molecular weight; MWm: measured molecular weight.: LC-MS analysis of Mamb1 after 4h in human plasma. Sequences of the Peaks A and C and mass analysis confirming the proteolytic cleavage observed. MWth: theoretical molecular weight; MWm: measured molecular weight.

**Suppl. Fig. 3:**
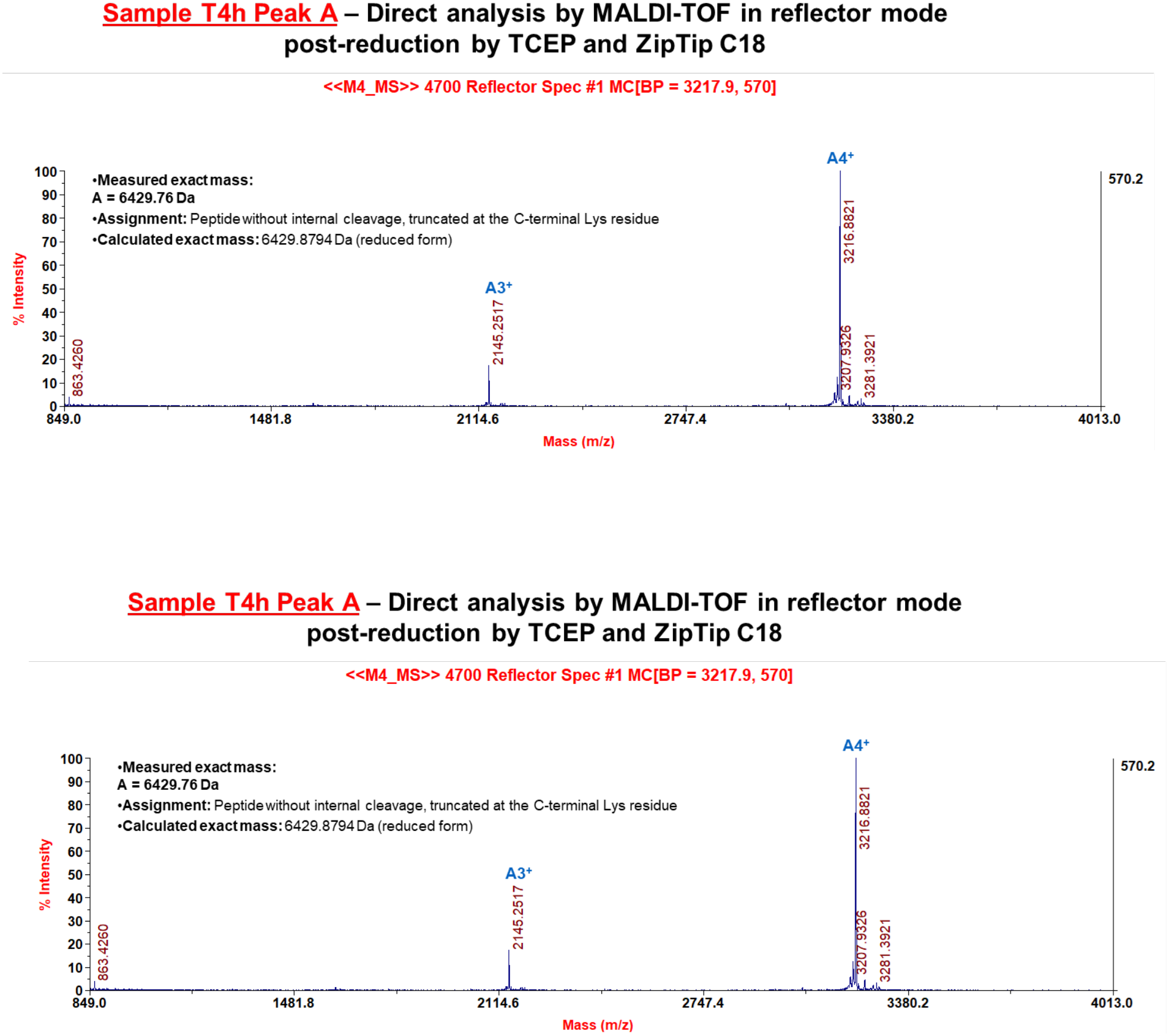
Peak A MALDI-TOF analysis pre- and post-reduction.

**Suppl. Fig. 4:**
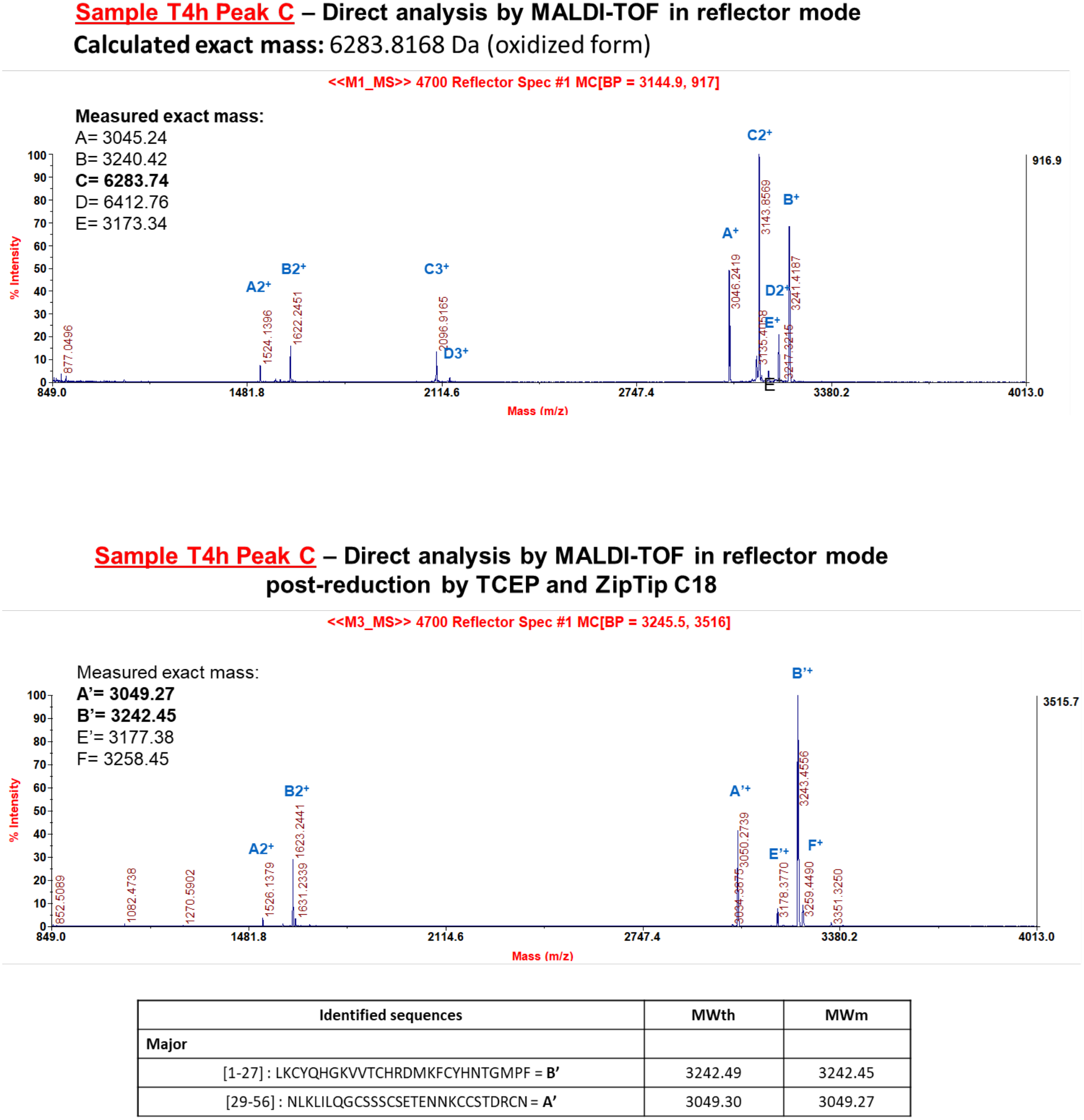
Peak C MALDI-TOF analysis pre- and post-reduction.

**Suppl. Fig. 5:**
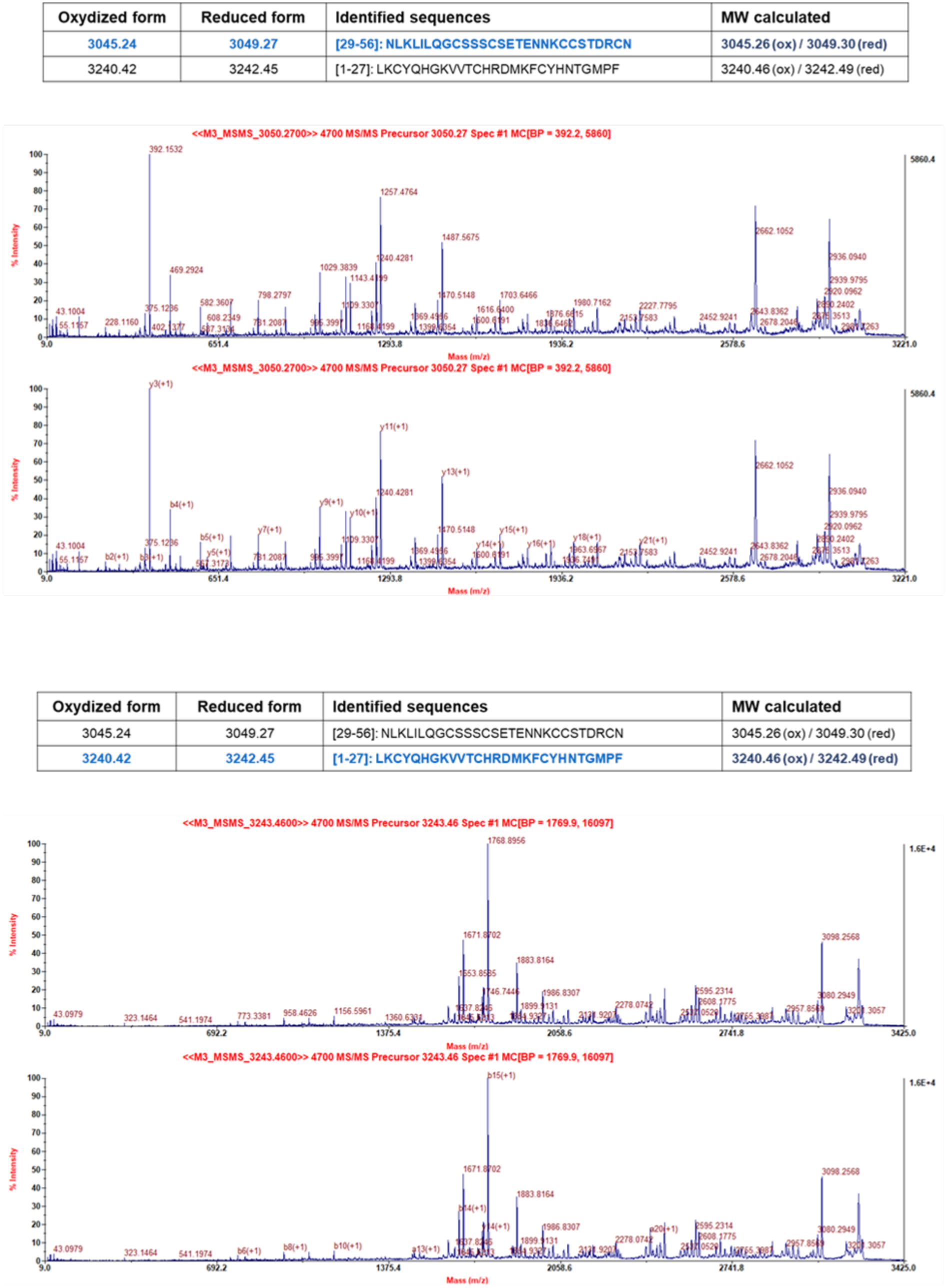
MS/MS analysis of Peak C fragments.

**Suppl. Fig. 6:.**
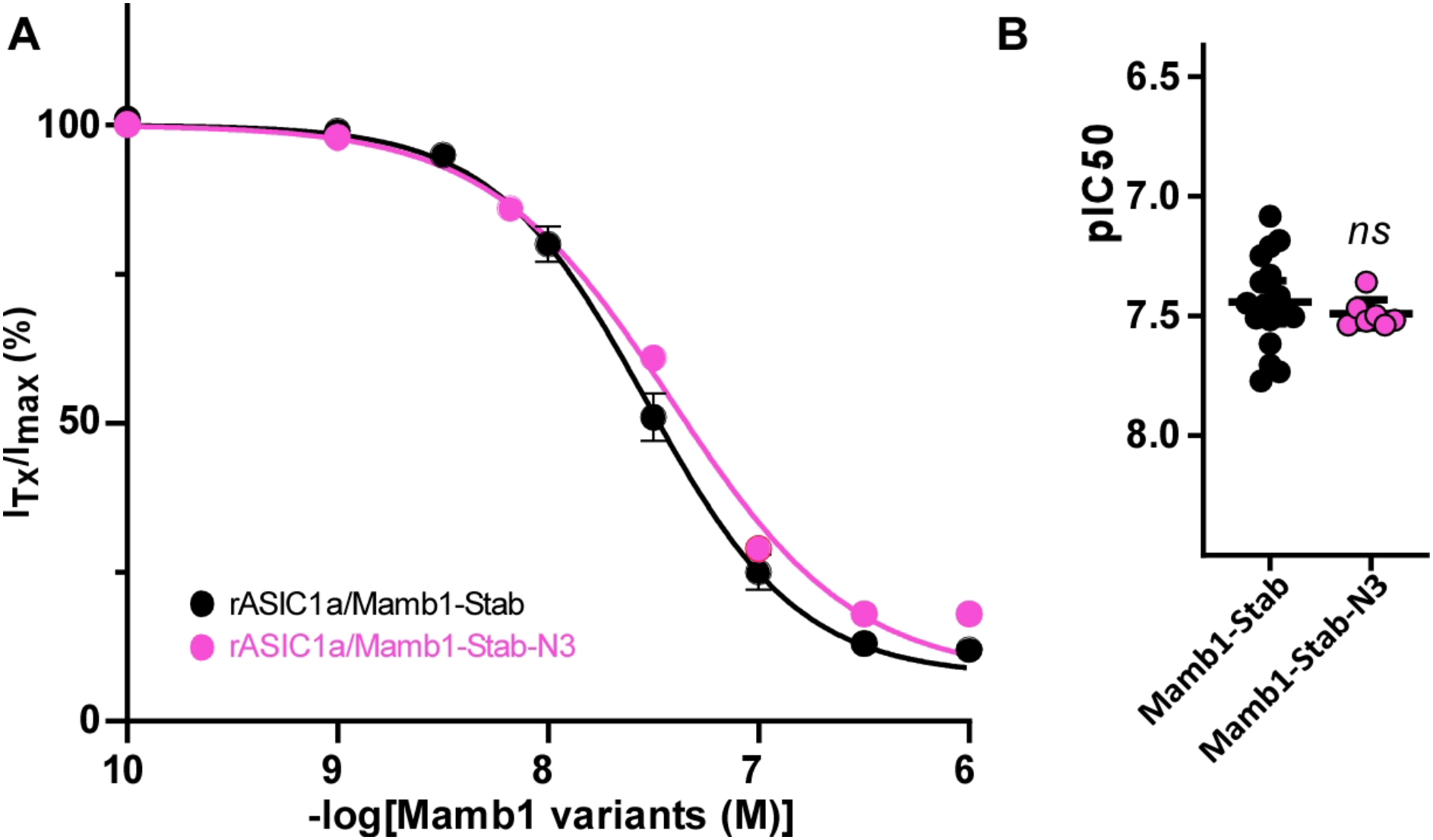
Mamb1-Stab-N3 inhibitory properties on rASIC1a current compared to Mamb1-Stab. **A)** Mean +/− SEM of normalized current amplitude ratio I_Tx_/I_max_ (%) is plotted against Toxin concentration -Log [Toxin (M)] and fitted by a Hill sigmoid starting from 100%, n= 19 and n=7 for Mamb1-Stab and Mamb1-Stab-N3, respectively. Mean Hill slopes with 95% confidence intervals, are 1.2 (1.0 to 1.4) and 1.0 (0.9 to 1.1), respectively. **B)** Statistical analysis of pIC50. No statistically significant difference in half-maximal inhibitory concentrations: mean pIC_50_ with 95% confidence intervals are 7.44 (7.35 to 7.53) and 7.49 (7.43 to 7.55); Unpaired-T test: *^ns^* P > 0.05; respectively. Calculated IC_50_ (= 10^-pIC50^) are 36 nM and 32 nM, respectively.

**Suppl. Fig. 7:**
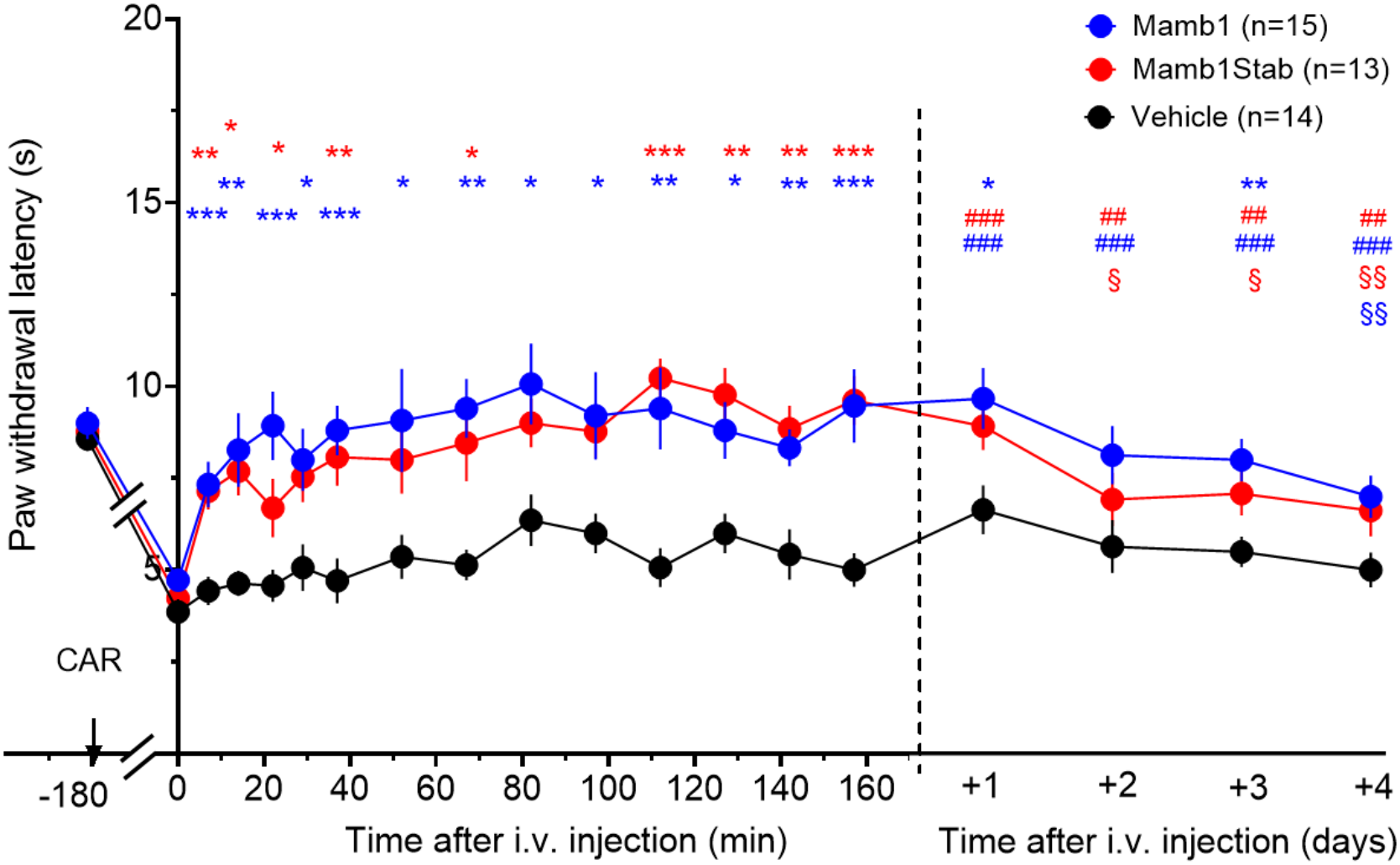
Similar long-lasting (5 days) anti-hyperalgesic time-course of Mamb1-Stab and Mamb1 following a single i.v. injection in the CAR model of inflammatory mouse pain model. Left hindpaw withdrawal latency (s) from a heated bath at 46°C was repetitively measured during 157 min on the day 1 of i.v. injection, and then each day during 4 days more and plotted as a function of time. After that a reproducible baseline value was obtained after a habituation period (point at −180 min), 2% carrageenan solution (NaCl 0.9%) was intraplantarly injected in the hindpaw to induce a local inflammation (CAR). After 2.5 h, the inflammation-induced hyperalgesic control paw latency was measured, before performing a caudal i.v. injection of tested compounds or corresponding vehicles at t=0. *: p<0.05, **: p<0.01, ***: p<0.005 vs vehicle; ##: p<0.01, ###: p<0.005 vs control inflammation-induced hyperalgesia (t=0 min); §: p<0.05, §§: p<0.01 vs baseline (−180 min), two-way Anova + Bonferroni post-hoc test. Symbols shown in the color corresponding to the data to which they refer.

**Suppl. Table 1:** Terminal body weight (TBW) and organ weights following a single intravenous injection of Mamb1-Stab (MTD). No organ weight changes were observed.

| **Group No** |  | **TBW (g)** | **HEART (g)** | **KIDNEY (g)** | **LIVER (g)** |
|---|---|---|---|---|---|
| **1<br>400 µg/kg** | **n** | 3 | 3 | 3 | 3 |
|  | **mean** | 198,3 | 0,884 | 1,61 | 7,86 |
|  | **SD** | 16,008 | 0.120 | 0,18 | 0.69 |
| **2<br>1,000 µg/kg** | **n** | 3 | 3 | 3 | 3 |
|  | **mean** | 215.700 | 0.871 | 1,69 | 8.24 |
|  | **SD** | 19.840 | 0.032 | 0.09 | 1.09 |
| **3<br>4,000 µg/kg** | **n** | 3 | 3 | 3 | 3 |
|  | **mean** | 202.567 | 0.847 | 1.57 | 8.34 |
|  | **SD** | 16.944 | 0.039 | 0.15 | 0.82 |

**Suppl. Table 2:** Body weight before and following repeated administration (once daily for one week, DRF) of Mamb1-Stab (4,000 µg/kg). No Mamb1-Stab-related changes in body weight were noted compared to control and pre-dose values.

| **Group No** |  | **Predose Day 1** | **Dosing Day 3** | **Dosing Day 4** | **Dosing Day 7** |
|---|---|---|---|---|---|
| **1<br>Vehicle** | **n** | 3 | 3 | 3 | 3 |
|  | **mean** | 163.6 | 176.9 | 177.5 | 187.7 |
|  | **SD** | 13,1 | 15.1 | 12.8 | 14.3 |
| **2<br>4,000 µg/kg** | **n** | 3 | 3 | 3 | 3 |
|  | **mean** | 165.0 | 182.4 | 185.8 | 198.8 |
|  | **SD** | 3.5 | 3.8 | 4.0 | 4,5 |

**Suppl. Table 3:**
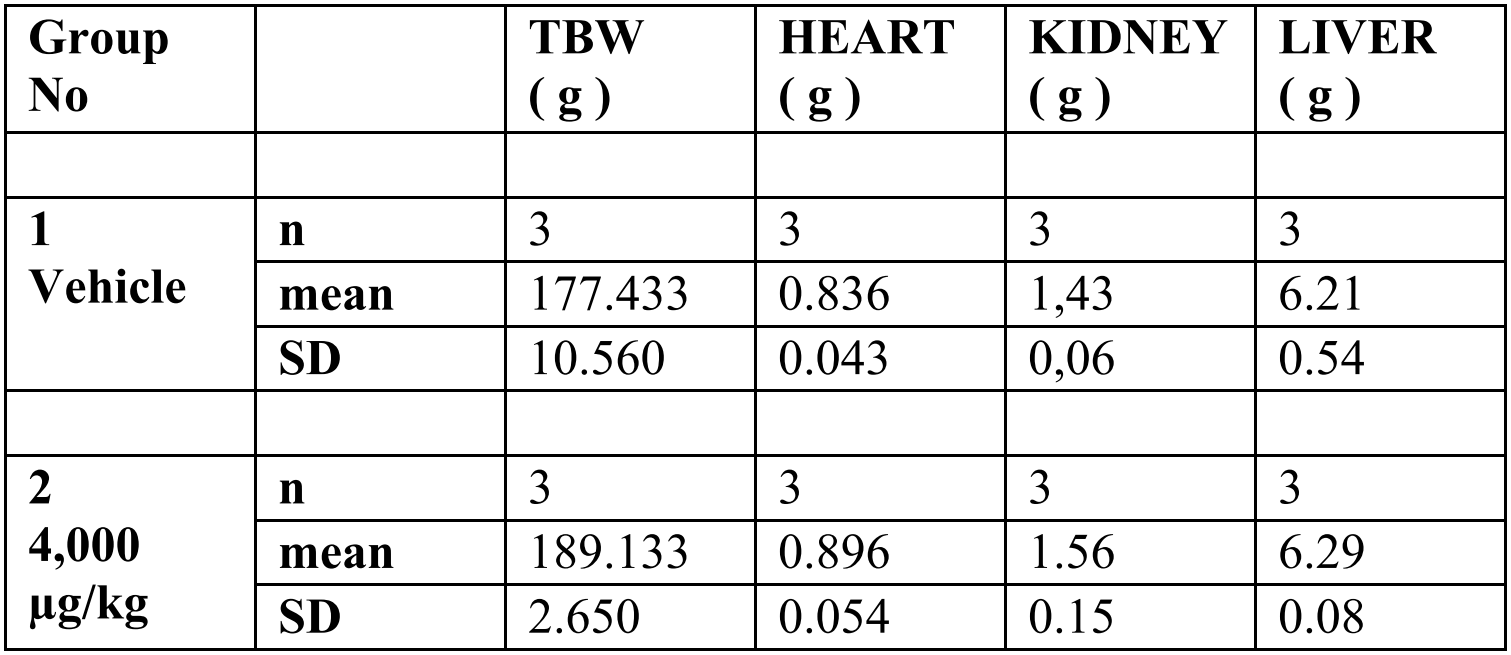
Terminal body weight (TBW) and organ weights following repeated administration (once daily for one week; DRF) of Mamb1-Stab (4,000 µg/kg). No Mamb1-Stab related changes in organ weights were observed compared to control values.

| **Group No** |  | **TBW<br>( g )** | **HEART<br>( g )** | **KIDNEY<br>( g )** | **LIVER<br>( g )** |
|---|---|---|---|---|---|
| **1<br>Vehicle** | **n** | 3 | 3 | 3 | 3 |
|  | **mean** | 177.433 | 0.836 | 1,43 | 6.21 |
|  | **SD** | 10.560 | 0.043 | 0,06 | 0.54 |
| **2<br>4,000 µg/kg** | **n** | 3 | 3 | 3 | 3 |
|  | **mean** | 189.133 | 0.896 | 1.56 | 6.29 |
|  | **SD** | 2.650 | 0.054 | 0.15 | 0.08 |

## Data availability

Data will be made available on request.

## Notes

### Competing Interest Statement

The authors have declared no competing interest.

